# A split-luciferase platform for rapid in vivo screening of blood-brain barrier penetrating proteins

**DOI:** 10.64898/2026.12.18.775075

**Authors:** Yibo He, Qihui Wan, Jiaxin Zeng, Danni Hu, Qin Qin, Chao Gao, Hui Wang, Wenhui Zhou, Tianlei Ying, Cheng Li, Hongcheng Shi, Yichi Su

## Abstract

The development of brain-targeted proteins is constrained by the lack of rapid *in vivo* methods for evaluating blood-brain barrier (BBB) crossing efficiency, as conventional measurements rely on terminal tissue extraction, a labor- and resource-intensive process. To address this, we engineered ACCESS (Assessing Cerebral Crossing Efficiency via Split-luciferase Signal), a bioluminescence imaging platform that employs a neuron-displayed split-luciferase reporter to non-invasively assess the brain delivery efficiency of peripherally administered, HiBiT-tagged therapeutics. Using ACCESS, we rapidly screened nanobodies targeting the human transferrin receptor (hTfR), while orthogonal biochemical quantification confirmed that the bioluminescence readout reflects genuine brain penetration. Within two weeks using a small cohort, we characterized nanobody dose-dependence, phamacokinetics and the impact of administration route, and validated anti-hTfR nanobodies as "Trojan horse" vehicles for delivering payloads into the brain. ACCESS thus represents an advance over conventional biochemical methods, offering a scalable strategy to streamline *in vivo* screening and accelerate the discovery of next-generation neurotherapeutics.

## Introduction

Central nervous system (CNS) disorders represent a critical global health challenge, yet effective therapeutics remains difficult to develop. A main obstacle is the blood-brain barrier (BBB), a selective border of endothelial cells and tight junctions that limits the CNS-entry of most peripherally administered theranostic agents, particularly macro-biomolecules such as antibodies and enzymes^1,2^. Indeed, insufficient brain exposure is increasingly recognized as a primary cause of failure for CNS-targeted agents^3^. Beyond restricting delivery, the BBB also complicates drug characterization, particularly the assessment of in-brain concentration^4–6^. Whereas serum pharmacokinetics (PK) can be routinely profiled via non-invasive, longitudinal blood sampling, such measurement fails to reflect intracerebral drug exposure. Determining brain exposure therefore relies on terminal tissue extraction, a labor- and resource-intensive process that requires large animal cohorts and limits experimental throughput^5,6^.

We reasoned that a non-invasive platform for evaluating brain delivery of proteins would accelerate CNS drug development, particularly by facilitating the screening of novel BBB-crossing approaches. Current delivery methods include physical interventions, such as focused ultrasound (FUS)-mediated BBB disruption^7^, and specialized nanoparticles or exosomes^8^. Among molecular strategies, the “Trojan horse” strategy exploiting receptor-mediated transcytosis (RMT) has proven especially promising, yielding therapeutics now in clinical trials^9,10^. In RMT, circulating ligands such as transferrin, insulin, and lipoproteins bind cognate receptors on brain endothelial cells and are actively transported across the BBB^9,10^. The transferrin receptor (TfR) represents the most extensively characterized target for this purpose, leading to diverse TfR binders as delivery vehicles, including engineered Fc domains, antibody fragments, single-chain Fvs, and nanobodies (Nb)^11–15^. A convenient method to visualize and evaluate the real-time uptake of these vehicles would therefore be invaluable for optimizing next-generation neurotherapeutics.

Molecular imaging offers a rapid complement to conventional biochemical analysis, yet current modalities face limitations. Fluorescence imaging combined with whole-body tissue clearing can map the biodistribution of antibodies fused to “Trojan horse” vehicles^16^, but remains a labor-intensive terminal procedure providing only a static snapshot. Positron emission tomography (PET) enables non-invasive tracking of radiolabeled agents^17^, yet cannot reliably distinguish molecules circulating in the cerebral vasculature from those that have penetrated into the brain parenchyma. Besides, PET requires specialized, costly instrumentation, and its radioactivity raises safety concerns. Moreover, installing radioisotopes or fluorophores typically requires complex chemical conjugation. In contrast, *in vivo* bioluminescence imaging (BLI) is an accessible, non-invasive optical technique^18,19^. Coupled with genetically encoded indicators, BLI has been applied to monitor the in-brain pharmacodynamics of small molecules, making it an ideal modality for establishing a robust screening platform to evaluate BBB-crossing efficiency for proteins^20,21^.

Here, we introduce a split-luciferase strategy for non-invasive optical screening of brain-targeted proteins, termed ACCESS (**<u>A</u>**ssessing **<u>C</u>**erebral **<u>C</u>**rossing **<u>E</u>**fficiency via **<u>S</u>**plit-luciferase **<u>S</u>**ignal) (**Fig. 1a**). This platform leverages the NanoLuc (NLuc) luciferase system and its optimized substrate, Cephalofurimazine-9 (CFz-9), which enhances intracerebral bioluminescence^22–24^. NLuc can be split into a large subunit (LgBiT) and a high-affinity 11-amino-acid peptide tag (HiBiT)^25^. In ACCESS, an LgBiT-based reporter is displayed on the neuronal surface via AAV transduction, while protein candidates fused to the HiBiT tag are administered systemically. Only proteins that cross the BBB can reconstitute an active luciferase with the displayed LgBiT, so the resulting bioluminescence reports intracerebral exposure directly. Given its small size, HiBiT can be appended to candidate proteins without complicating preparation or compromising their functions. Because reporter expression and longitudinal substrate administration are non-toxic^22,23^, ACCESS enables rapid screening of multiple transport vehicles using few animals, providing a versatile and high-throughput tool for CNS drug development.

**Fig. 1.**
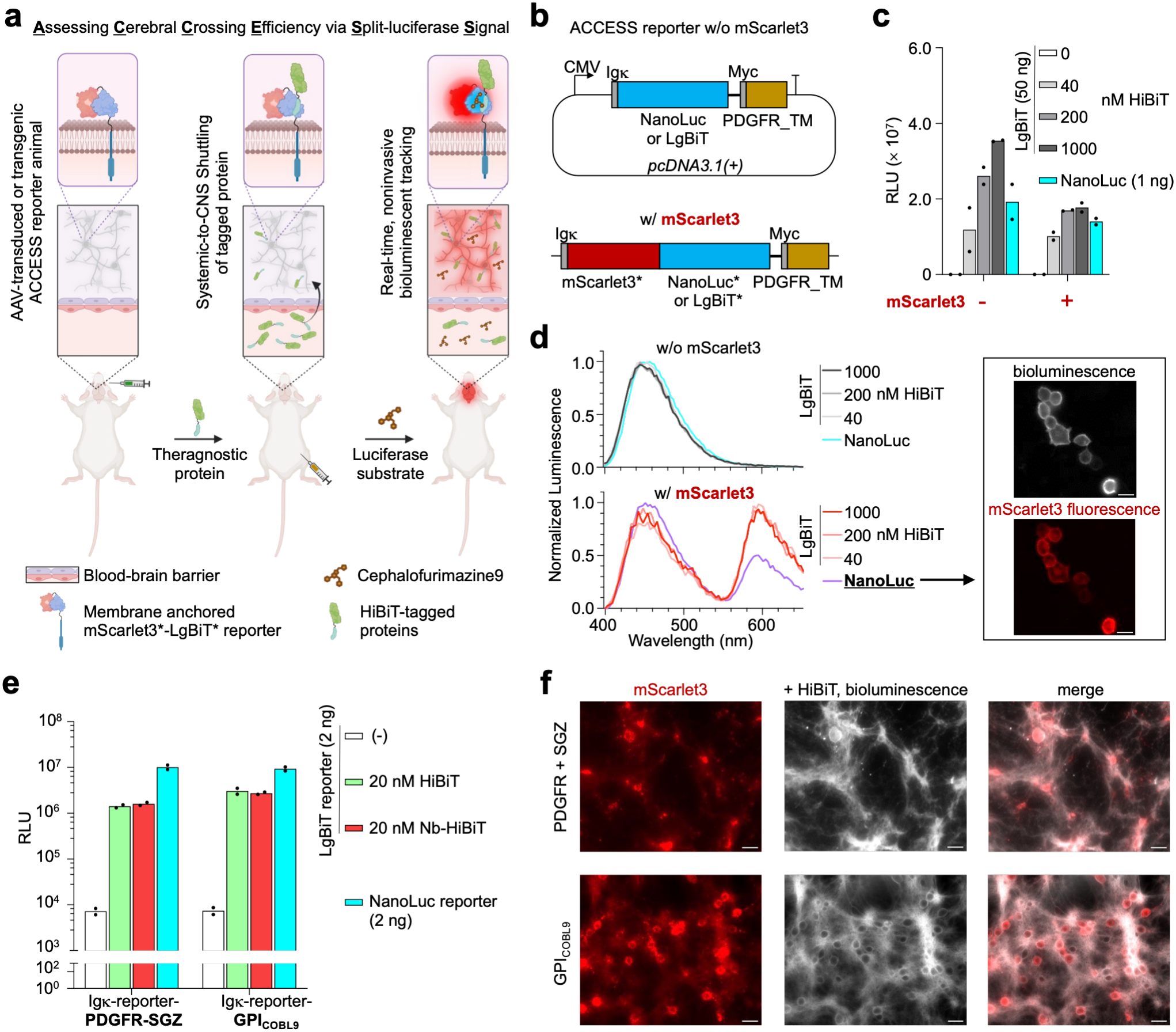
Design and optimization of the cell-surface-displayed ACCESS reporter. **a**, Schematic illustration of the ACCESS strategy. **b,** Design of the cell-surface–displayed ACCESS reporter constructs and NLuc controls. **c-d,** Bioluminescence intensity (**c**) and emission spectra (**d**) of HEK293 cells transfected with the indicated ACCESS reporter plasmids and incubated with exogenous HiBiT peptide. In the box, images of NLuc bioluminescence and mScarlet3 fluorescence from the NLuc with mScarlet3 control (scale bar 20 μm). **e**, Bioluminescence measurements of HEK293 cells transfected with the ACCESS reporter plasmids with optimized anchor domains and incubated with exogenous HiBiT-containing peptides or proteins. **f**, Representative images of bioluminescence and mScarlet3 fluorescence of primary neurons transduced with ACCESS reporter-encoded AAV and incubated with exogenous HiBiT peptide (scale bar 10 μm).

In this study, we validate the ACCESS platform by rapidly screening a panel of anti-hTfR Nbs for brain delivery efficiency. We first designed and optimized a neuron-surface ACCESS reporter suitable for *in vivo* application, then demonstrated that fusion with the small HiBiT tag preserves Nb functionality. Using an hTfR knock-in mouse line transduced with AAV-encoded ACCESS reporters, we established proof-of-concept by screening these candidates and evaluating key pharmacological parameters, including dose-dependency and the impact of administration route on brain uptake. Together, our findings establish ACCESS as an efficient, cost-effective, and non-invasive solution for bioluminescent screening of in-brain delivery efficiency.

## Results

### Design and optimization of the cell-surface ACCESS reporter

To enable non-invasive screening of brain exposure via *in vivo* bioluminescence imaging (BLI), we first designed and optimized the split-luciferase-based ACCESS reporter (**Fig. 1a**). The LgBiT-based reporter must be expressed within the brain parenchyma, on cells shielded by the BBB rather than those comprising it. Although the reporter could in principle be targeted to multiple subcellular compartments, for this proof-of-concept we focused on neuron-surface display, as many theranostic proteins act on cell-surface receptors^26,27^. We fused LgBiT to the N-terminus of the PDGFR transmembrane domain using the pDisplay system^28^ (**Fig. 1b**). A constitutively active NLuc control was included to benchmark the reconstituted HiBiT-LgBiT bioluminescence. Because mammalian tissue strongly absorbs light below 600 nm, deep-tissue imaging requires emission red-shifted from NLuc’s 450-nm peak^24^. We therefore fused mScarlet3 (ref.^29^), a high-performance red fluorescent protein, to the N-terminus of LgBiT (or NLuc), enabling bioluminescence resonance energy transfer (BRET) for enhanced tissue penetration (**Fig. 1b**).

In transiently transfected HEK293 cells incubated with chemically synthesized HiBiT peptide, bioluminescence increased dose-dependently, slightly dimmer than the NLuc control (**Fig. 1c**), confirming reporter display and accessibility to the cell-impermeable HiBiT peptide. The mScarlet3-fused reporter displayed similar performance and brightness while achieving high BRET efficiency, with nearly 50% of emission exceeding 560 nm (**Fig. 1d**). Its membrane localization was verified by mScarlet3 fluorescence and NLuc bioluminescence imaging (**Fig. 1d**). Notably, BRET efficiency was higher for the mScarlet3-LgBiT fusion than the mScarlet3-NLuc control, suggesting that LgBiT-specific mutations favor a more advantageous interaction with mScarlet3 for energy transfer.

Because surface-display efficiency depends on signal peptides and anchors and varies by cell type, we optimized the reporter architecture for neurons. Building on reports that a modified Stargazin (SGZ) cytosolic fragment enhances neuron-surface display^28^, and screening glycosylphosphatidylinositol (GPI) anchors with various signal peptides^28^ (**Supplementary Fig. 1**), we selected two constructs: the SGZ-enhanced PDGFR construct, for its high signal intensity, and the GPI_COBL9_ variant, for its slightly higher sensitivity to HiBiT-fused Nb. Both variants demonstrated high HiBiT specificity, yielding signals comparable to those of NLuc controls (**Fig. 1e**). We therefore cloned them, with the NLuc controls, into an AAV vector under the neuron-specific hSyn promoter and packaged them into viral particles. In transduced primary neurons, mScarlet3 imaging revealed higher intracellular retention and thus a lower membrane-to-cytosol ratio than in HEK293 cells, confirming the cell-type dependency of surface display (**Fig. 1f**). Nevertheless, HiBiT-peptide incubation confirmed that a substantial fraction of the ACCESS reporter reached the neuronal plasma membrane, resulting in robust surface-localized bioluminescence (**Fig. 1f**). Collectively, these results demonstrate the optimized neuronal display of red-shifted ACCESS reporters, establishing a validated AAV-based toolkit for the *in vivo* ACCESS platform.

### Functional preservation of anti-hTfR nanobodies by minimal HiBiT tagging

For a proof-of-concept of ACCESS, we produced a panel of HiBiT-fused Nbs with the potential to cross the BBB and reconstitute signal with the LgBiT-based reporter (**Fig. 1a**). Leveraging the transferrin receptor (TfR)-mediated transcytosis pathway^14,16,30^, we selected five recently developed Nbs against human TfR (hTfR): T29-1, T30-1, T36-2, T10-1 and T3-1 (**Fig. 2a**), with the mCherry-binding Nb LaM-4 as a negative control^31,32^. The HiBiT tag was fused to the C-terminus of each Nb (**Fig. 2b**), away from the N-terminal complementarity-determining regions (CDRs) that mediate epitope binding^33^, to minimize steric interference. Using our optimized cytoplasmic expression and purification protocol^34^ **(Supplementary Fig. 2, Supplementary Note 1)**, we produced the full panel of HiBiT-fused Nbs, confirming their size and purity by SDS-PAGE (**Fig. 2b**).

**Fig. 2.**
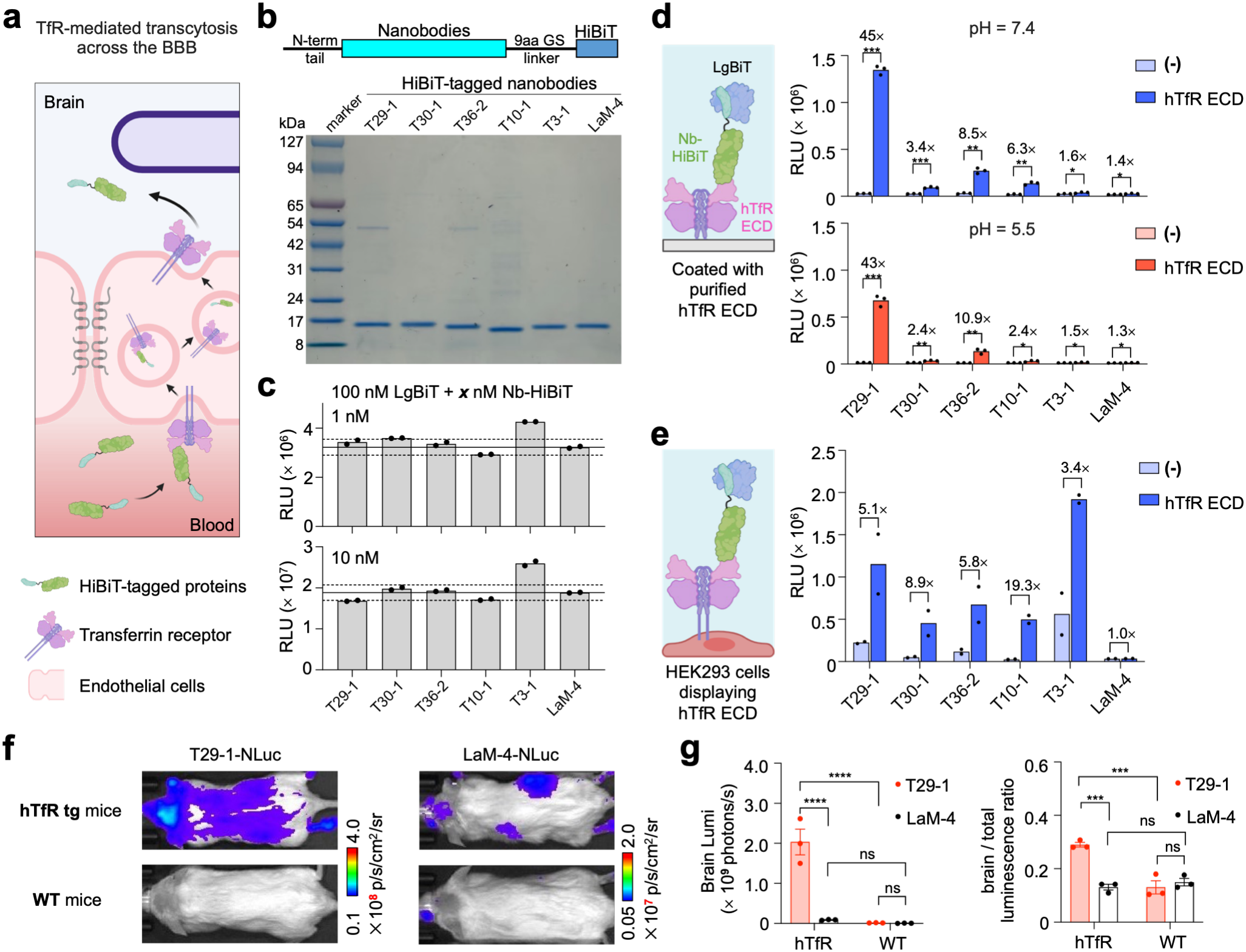
Characterization of tagged anti-hTfR nanobodies. **a**, Schematic illustration of TfR–mediated transcytosis across the blood–brain barrier, enabling transport of HiBiT-tagged proteins. **b**, Design of HiBiT-tagged anti-hTfR nanobody constructs and SDS–PAGE analysis of the purified fusion proteins. **c**, In vitro bioluminescence generated by complementation between HiBiT-tagged nanobodies (top, 1 nM; bottom, 10 nM) and 100 nM LgBiT protein. Dash lines indicated the range of 90% -110% signal relative to LaM-4 control. **d**, Binding of HiBiT-tagged anti-hTfR nanobodies to the microwells coated with purified hTfR ECD under different pH conditions (top, physiological pH 7.4; bottom, endosomal acidic pH 5.5). Data are presented as mean values *±* s.d. P values were determined by two-tailed Student’s unpaired t-test. *, <0.05; **, <0.001; ***, <0.0001. **e**, Binding of HiBiT-tagged anti-hTfR nanobodies to the hTfR ECD expressed and displayed on HEK293 cells. **f,g**, In vivo BLI of hTfR tg and WT BALB/c mice 1.5 h after injection of T29-1-NLuc or LaM-4-NLuc fusion proteins and immediately after CFz-9 administration (one-third of the reference dose, see Methods). **f**, Representative images at peak signal intensity. **g**, Peak luminescence from the brain region (left) and the brain-to-total luminescence ratio (right). Data are presented as mean ± s.d.. P values were determined by two-way ANOVA with no multiple-comparisons correction. ns, not significant; ns, not significant; ***, <0.001; ****, <0.0001.

The minimal 11-aa HiBiT tag is a key design feature of ACCESS: its small size mitigates functional interference, simplifies linker design, and ensures tag exposure for cross-candidate comparison. We therefore assayed whether the purified HiBiT-fused Nbs retained both intended functions: LgBiT reconstitution and hTfR extracellular domain (ECD) binding. For LgBiT reconstitution, HiBiT-fused Nbs (1 and 10 nM) incubated with excess LgBiT (100 nM) generated robust, comparable bioluminescence after substrate addition, with less than 1.1-fold variation across the panel (except T3-1, 1.3-fold relative to LaM-4) (**Fig. 2c**). This variation remained consistent between the 1 nM and 10 nM measurements, indicating that the HiBiT-LgBiT affinity is conserved across the Nb fusions and that the HiBiT tag remains accessible and functional. For hTfR ECD binding, we developed a bioluminescence-based ELISA, incubating Nbs in hTfR ECD-coated or uncoated wells and quantifying bound Nbs with excess LgBiT and substrate. At physiological pH (7.4), all anti-hTfR Nbs (except T3-1) exhibited strong, specific binding (>3-fold enrichment), whereas LaM-4-HiBiT did not (**Fig. 2d**), confirming that neither the HiBiT fusion nor the N-terminal peptide remnant abolishes the hTfR binding for most tested Nbs. Because transcytosis requires dissociation from TfR in the acidic endosome (pH ≈ 5.5) to evade lysosomal degradation^35,36^ **(Fig. 2a)**, we also tested binding at pH 5.5 and found that most Nbs retained high enrichment (except T10-1, dropping from 6.3- to 2.4-fold) (**Fig. 2d**).

To test binding in a biologically relevant context, we assessed Nb binding to cell-surface hTfR, where the crowded microenvironment might interfere with antigen recognition (**Fig. 2e**). All five anti-hTfR Nbs bound HEK293 cells expressing surface-displayed hTfR ECD more strongly than empty-vector-transfected controls, whereas the LaM-4-HiBiT control showed no binding to either (**Fig. 2e**). Using the same set of *in vitro* assays, we also confirmed that the Nb-HiBiT linker is tolerant of design variation, as GS linkers of varying length performed similarly, underscoring the modularity and ease-of-use of ACCESS and minimizing linker optimization for future candidates (**Supplementary Fig. 3, Supplementary Note 2**).

Finally, to extend validation of hTfR binding *in vivo*, we retro-orbitally injected T29-1- and LaM-4-NLuc fusions (**Supplementary Fig. 4a**) into hTfR knock-in (hTfR tg) and wild-type (WT) BALB/c mice. *In vivo* BLI revealed higher brain luminescence and brain-to-total ratio for the T29-1-NLuc fusion in hTfR tg mice than in all controls (T29-1-NLuc in WT, or LaM-4-NLuc in either strain), confirming hTfR-specific binding of T29-1 *in vivo* (**Fig. 2f-g, Supplementary Fig. 4b**). However, this intact NLuc signal reflects hTfR-dependent brain accumulation but cannot distinguish vasculature-bound from parenchyma-penetrated Nb. Resolving genuine BBB penetration therefore requires the split-luciferase ACCESS reporter, which we next deployed *in vivo*.

### In vivo proof-of-concept and orthogonal validation of ACCESS

Having generated the ACCESS reporter-encoded AAVs and the panel of HiBiT-fused anti-hTfR Nbs, we sought to validate the ACCESS platform in hTfR tg mice, beginning by selecting the optimal *in vivo* membrane anchor. The two AAV2/9-hSyn-mScarlet3-NLuc control vectors (GPI-COBL9 or PDGFR-SGZ anchor) were stereotactically injected (2.5 × 10^8^ vg) into the primary motor cortex (M1) of WT BALB/c mice, with injection accuracy and reporter expression confirmed by *ex vivo* fluorescence imaging (**Supplementary Fig. 5a, b**). Several weeks post-transduction, mice were imaged following intraperitoneal (i.p.) administration of CFz-9. Bioluminescence kinetics were monitored and the peak signal intensity was utilized for quantitation. The GPI-COBL9 anchor was ∼2-fold brighter than PDGFR-SGZ (**Supplementary Fig. 5a**), a difference reproduced in C57BL/6 mice, confirming the robustness of the GPI-COBL9 anchor across genetic backgrounds (**Supplementary Fig. 5c, d**). Because the ACCESS reporter is intrinsically dimmer than full-length NLuc (**Fig. 1e**), we confirmed that escalating AAV titer 2.5- or 5.0-fold raised bioluminescence proportionally (**Supplementary Fig. 5e, f**), showing the signal can be boosted when detection is challenging. Nonetheless, we retained the standard dose (2.5 × 10⁸ vg) for subsequent demonstrations to avoid the toxicity and BBB disruption associated with high viral loads.

To establish the *in vivo* ACCESS screening workflow, we injected the optimized AAV2/9-hSyn-mScarlet-LgBiT-GPI-COBL9 into both hTfR tg and WT mice. Several weeks post-transduction, mice received one of three HiBiT-fused Nbs, two representative anti-hTfR Nbs (T29-1 and T30-1) or the negative control LaM-4, via retro-orbital injection, followed by i.p. administration of CFz-9 to enable in vivo BLI (**Fig. 3a**). To minimize the impact of inter-subject variability in reporter expression, we employed a randomized crossover experimental design, in which the same cohort received each protein on separate days. This rigorous approach ensured robust comparisons, although AAV-mediated expression is generally reported to remain stable between 3–6 weeks post-infection^37^.

**Fig. 3.**
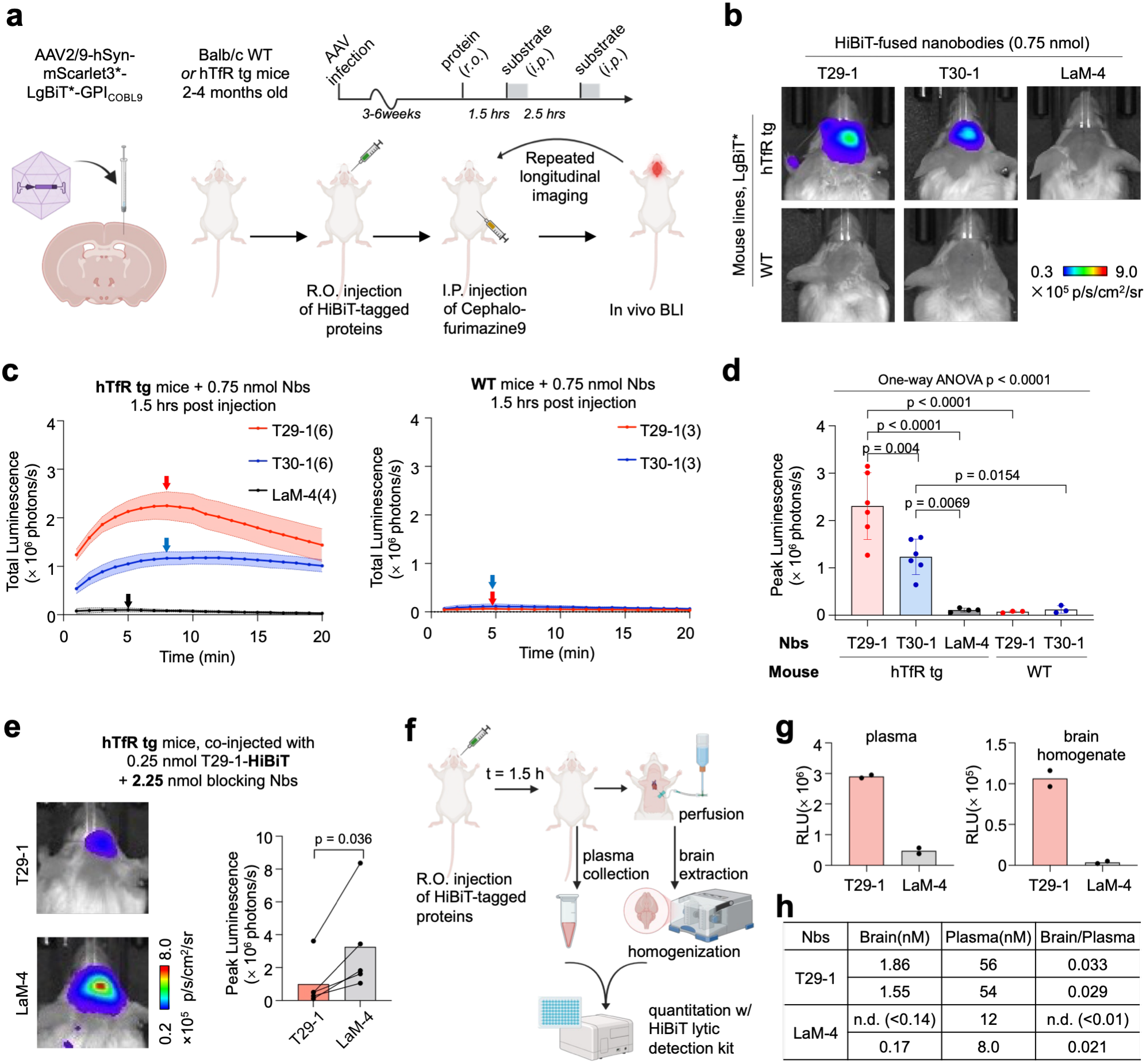
In vivo validation of ACCESS in hTfR mice. **a-c**: In vivo ACCESS-based assessment of hTfR-dependent brain delivery of HiBiT-fused nanobodies. **a**, Schematic of the experimental design. **b**, Representative images at peak signal intensity. **c**, Total bioluminescence intensity over the imaging window in hTfR tg mice (left) and WT mice (right), acquired 1.5 h after injection of HiBiT-tagged nanobodies and immediately following intraperitoneal CFz-9 administration (two-thirds of the reference dose, see Methods). Data are presented as mean ± s.e.m. (shaded area). **d**, Quantification and comparison of peak signal intensities. Data are presented as mean ± s.e.m. P values were calculated by one-way ANOVA followed by Tukey’s post hoc test. **e**, In vivo T29-1 blocking assay: BLI of mice co-injected with T29-1-HiBiT and a 9-fold molar excess of competing untagged Nb (T29-1 or LaM-4), together with substrate CFz-9 (one-third of the reference dose). Left, representative images at peak signal intensity; right, quantification. Data are presented as mean; P values were calculated by a paired two-tailed t-test. **f–h**, Conventional biochemical quantitation of HiBiT-fused Nbs in mouse tissues. **f**, Schematic of the experimental design. **g**, Quantitation and comparison of T29-1-HiBiT and LaM-4-HiBiT in plasma and brain homogenate (n = 2 per group). **h**, Summary of the measured concentrations and calculated brain-to-plasma ratios of the injected HiBiT-fused Nbs.

In hTfR tg mice, robust bioluminescent signals were observed 1.5 hours after injection of either HiBiT-tagged T29-1 or T30-1, whereas mice LaM-4-HiBiT showed little detectable signal (**Fig. 3b–d, Supplementary Fig. 6a-b**). These data indicate that T29-1 and T30-1 achieve significantly higher brain exposure than the negative control, consistent with efficient BBB crossing. In contrast, the same Nbs failed to produce detectable signals in ACCESS-transduced WT mice (**Fig. 3c–d, Supplementary Fig. 6c**), confirming that their BBB transport strictly depends on the human TfR antigen. We also performed a competition assay and found that excess untagged T29-1, but not untagged LaM-4, blocked the bioluminescence increase following HiBiT-tagged T29-1 injection (**Fig. 3e, Supplementary Fig. 7**), confirming that the T29-1-HiBiT-induced signal arose from specific hTfR binding rather than non-specific sticking.

To further validate that the ACCESS bioluminescence readout reflects genuine brain penetration, we performed an orthogonal, conventional biochemical quantification, extracting brains after HiBiT-tagged T29-1 or LaM-4 administration. After homogenization and further processing, a commercial HiBiT-detection assay measured the concentration of penetrated Nbs (**Fig. 3f**). Using standard curves established with naïve brain homogenate spiked with HiBiT-tagged Nbs, we estimated the brain T29-1-HiBiT at ∼1.7 nM, ∼10-fold higher than LaM-4-HiBiT (**Fig. 3g, Supplementary Fig. 8**). Plasma Nb concentrations, determined by the same strategy, were also higher for T29-1-HiBiT, consistent with its hTfR binding and correspondingly slower clearance (**Fig. 2f**). Critically, the brain-to-plasma ratio of T29-1-HiBiT (∼3%) was higher than that of LaM-4-HiBiT, confirming T29-1’s capacity for TfR-mediated transcytosis across the BBB and validating the ACCESS signal (**Fig. 3h**).

Building on these findings, we evaluated the remaining three anti-hTfR Nbs (T36-2, T10-1, and T3-1) in an independent cohort of AAV-transduced hTfR tg and WT mice, with T29-1 and LaM-4 as controls. Although signal intensities varied among the Nbs, all three produced significantly higher bioluminescence in hTfR tg mice than WT controls, validating their capacity to cross the BBB via the hTfR-mediated transcytosis (**Supplementary Fig. 9**). Notably, T3-1 showed a slightly higher signal in WT controls compared to the other anti-TfR Nbs. To investigate whether this depended on the route of administration, we injected same dose via tail vein. Although signal amplitude and variability were lower than with retro-orbital injection, T3-1 brain uptake remained detectable in WT controls, implying an additional, hTfR-independent BBB crossing mechanism (**Supplementary Fig. 9**). Collectively, these results validate ACCESS as a powerful and convenient platform for the rapid, non-invasive screening of proteins, enabling direct visualization of their BBB-crossing efficiency.

### Rapid, single-cohort characterization of brain delivery kinetics, dose, and route

Because the ACCESS strategy is non-invasive, enabling the visualization of administered proteins without the need for animal sacrifice or tissue collection, it offers a powerful method to rapidly screen and optimize theranostic regimens. To demonstrate this utility, we used ACCESS to evaluate key pharmacological parameters for anti-hTfR Nbs, specifically longitudinal exposure dynamics, dose-dependence, and route of administration.

In preliminary tests, we confirmed that ACCESS supports longitudinal imaging, benefiting from the rapid clearance kinetics of CFz-9, which peaks ∼5 min after administration and decays >90% within 60 min^22,23^. Consequently, sequential imaging sessions can be performed as often as hourly by re-dosing substrate. Acquiring a second timepoint at 4 h, T29-1 and T30-1 showed comparable decay (∼40–50% of signal at 1.5h; **Supplementary Fig. 10**), as did the remaining Nbs (T36-2, T10-1, T3-1; **Supplementary Fig. 11**). A two-dose comparison also confirmed dose-dependence: high-dose T30-1 (2.5 nmol, ∼1.6 mg/kg) gave markedly stronger signal than the low dose (0.75 nmol, ∼0.48 mg/kg). Notably, the high-dose signal continued rising at 4 h (**Supplementary Fig. 10c**), suggesting delayed accumulation under near-saturating conditions.

Building on these preliminary tests, we performed a comprehensive kinetic and dose-response characterization of T29-1-HiBiT, spanning three doses (0.2, 0.5, and 1.5 nmol) and five timepoints (0.5, 1.5, 3.5, 6.5, and 24 h) within a single experiment (**Fig. 4a-d, Supplementary Fig. 12**). The resulting time-courses resolved the full brain uptake and decay profile of a BBB-crossing nanobody non-invasively: signal rose to a peak at ∼1.5 h, declined to roughly half-maximal by ∼3.5 h, fell further by 6.5 h, and approached baseline by 24 h (**Fig. 4b**). Peak timing was consistent across all three doses, indicating dose-independent uptake kinetics, whereas peak amplitude scaled dose-dependently from 0.2 to 1.5 nmol within a near-linear range (**Fig. 4c**). Thus, in a single longitudinal experiment, ACCESS resolved both the temporal dynamics and the dose-proportionality of brain delivery, measurements that would conventionally require separate terminal cohorts at each dose and timepoint and a much larger quantity of the candidate protein (here, at least 15-fold more animals and five-fold more protein).

**Fig. 4.**
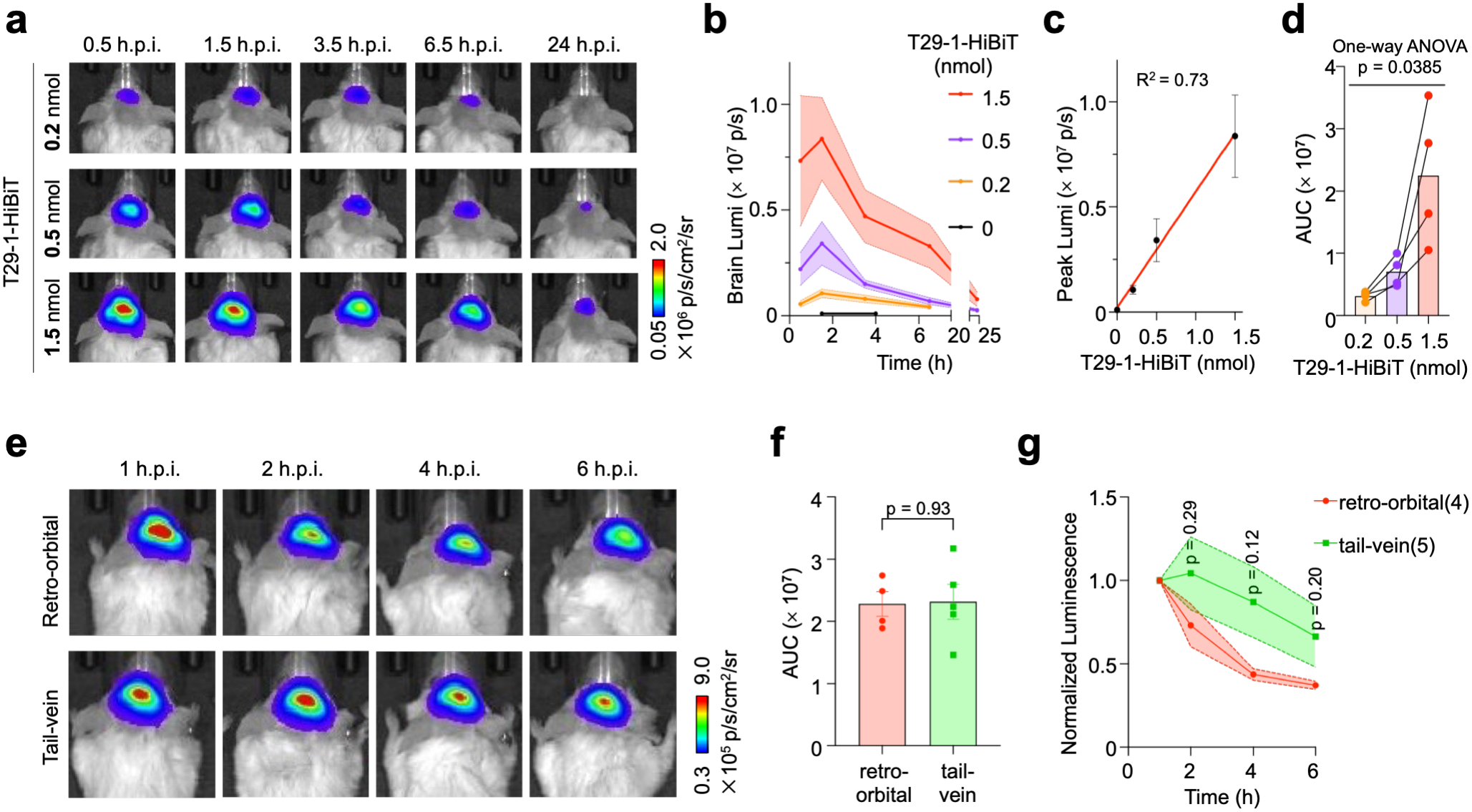
Brain uptake dynamics, dose-dependence, and administration routes of HiBiT-tagged anti-hTfR nanobodies. **a**, Representative images of hTfR tg mice injected with different doses of T29-1-HiBiT, acquired at the indicated time points after injection. **b**, Comparison of peak signal intensities within the 24-h window for different doses of T29-1-HiBiT. **c**, Linear regression of peak luminescence against the administered dose of T29-1-HiBiT. **d**, Comparison of the area under the curve (AUC) over the 24-h window after protein injection. Data are presented as mean; P values were calculated by one-way ANOVA followed by Tukey’s post hoc test. **e-g**, Dynamic analysis of HiBiT-tagged T29-1 administered via different routes in hTfR tg mice. **e**, Representative images collected at indicated time points after protein injection. **f**, Comparison of the AUC of bioluminescence signals. Individual data points represent biological replicates. Data are presented as mean ± s.e.m.; *P* values were determined by a two-tailed unpaired Student’s t-test. **g**, Time course of normalized bioluminescence signals following retro-orbital (red) and tail-vein (green) administration. Data are presented as mean ± s.e.m. (shaded area). *P* values at each time point were calculated using two-tailed unpaired Student’s t-test.

The route of administration is a critical parameter for clinical translation. Both retro-orbital venous sinus (r.o.) and lateral tail-vein intravenous (i.v.) injections deliver the theranostic agents into the systemic circulation. While prior studies suggested comparable serum PK for therapeutic antibodies administered via these two routes^38^, their impact on brain delivery kinetics had not been directly characterized. Comparing the brain uptake of T29-1-HiBiT by the two routes (**Fig. 4e-g, Supplementary Fig. 13**), we found comparable total brain exposure (**Fig. 4f**), but slower, more sustained uptake by the i.v. route (**Fig. 4g**), indicating a delayed brain accumulation of the Nb via the i.v. route.

### Assessment of brain penetration for nanobody-delivered protein payloads

The preceding characterizations established that anti-hTfR Nbs efficiently cross the BBB of hTfR tg mice, supporting their potential as "Trojan horse" vehicles for delivering proteins into the brain parenchyma. We next asked whether ACCESS could directly report the brain delivery of a larger cargo, simultaneously testing the platform’s applicability to therapeutic-sized proteins and the vehicle function of T29-1.

As a surrogate payload, we fused green fluorescent protein (GFP, ∼27 kDa) to the N-terminus of T29-1 (∼15 kDa) through a flexible GS linker to generate GFP-T29-1-HiBiT, alongside two controls: the non-targeting GFP-LaM-4-HiBiT and the vehicle-free GFP-HiBiT (**Fig. 5a**, **Supplementary Fig. 14a**). All three were expressed and purified from bacteria. On HEK293 cells displaying hTfR ECD, GFP-T29-1-HiBiT showed clear enrichment over empty-vector controls, whereas neither GFP-LaM-4-HiBiT nor GFP-HiBiT was enriched, confirming that the N-terminal GFP payload does not perturb T29-1’s hTfR binding (**Fig. 5b**). In hTfR tg mice, GFP-T29-1-HiBiT generated a >20-fold bioluminescence signal over both controls (**Fig. 5c-d**), demonstrating that the T29-1 vehicle actively shuttles its GFP cargo across the BBB into the brain parenchyma (**Supplementary Fig. 15**). Notably, the *in vitro* LgBiT reconstitution assay indicated that HiBiT accessibility is modestly size-dependent: both payload constructs gave slightly lower reconstitution signal than the vehicle construct T29-1-HiBiT and the control GFP-HiBiT (**Supplementary Fig. 14b**). Nevertheless, the robust in-brain signal confirmed that the C-terminal HiBiT tag remained accessible, validating ACCESS for cargo beyond the size of a single nanobody.

**Fig. 5.**
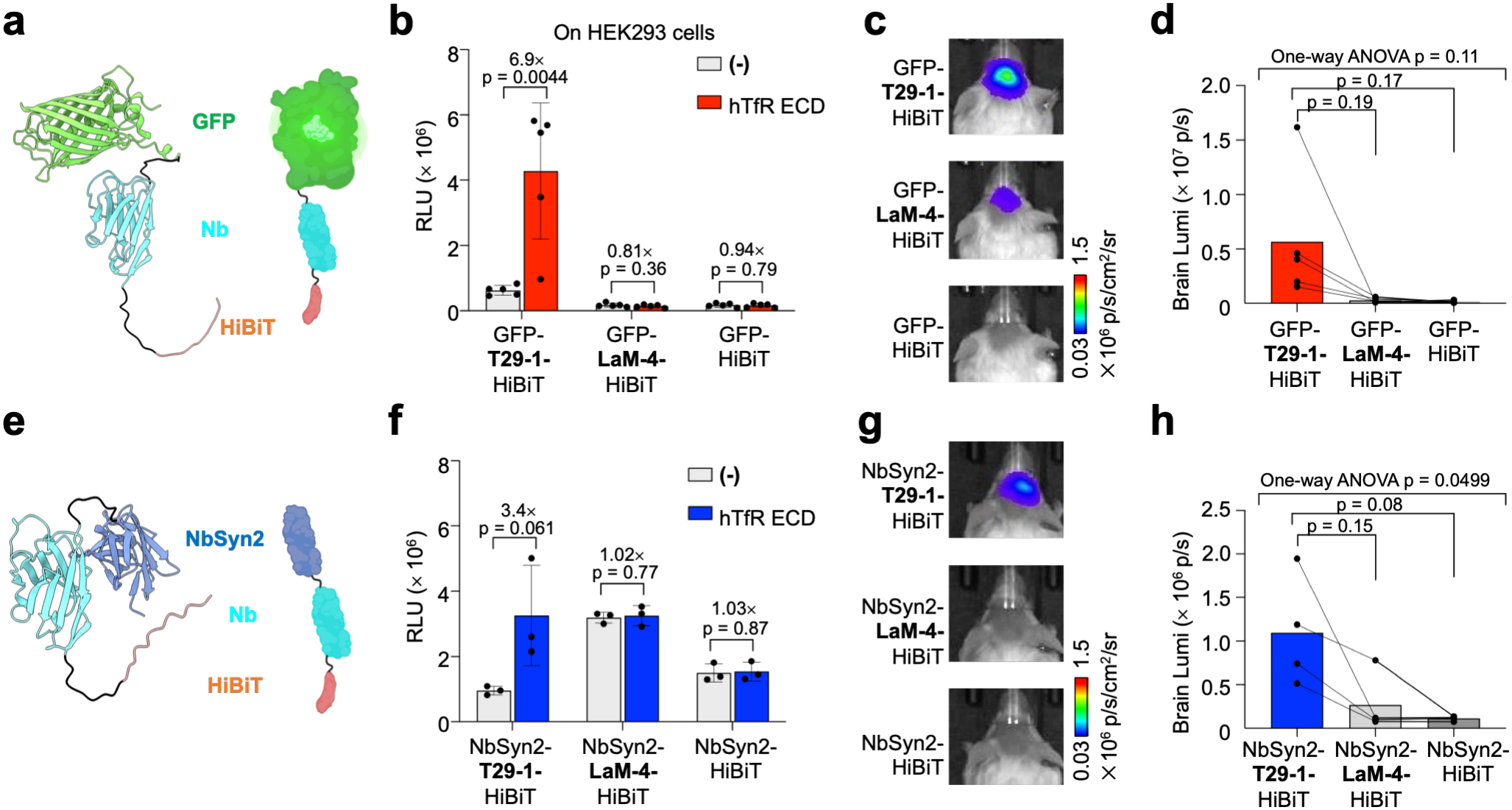
Assessment of brain penetration for nanobody-delivered protein payloads. **a–d**, GFP payload; **e–h**, NbSyn2 payload. **a,e**, Predicted structural model (left, by AlphaFold3) and schematic illustration of the payload fused to T29-1 and the HiBiT tag. **b,f**, Binding of the payload fusions to hTfR ECD expressed and displayed on HEK293 cells. Data are presented as mean values *±* s.d. P values were determined by two-tailed Student’s unpaired t-test. **c,g**, Representative images from in vivo ACCESS evaluation of the payload fusions in ACCESS-expressing hTfR tg mice, 1.5 h after protein injection. **d,h**, Quantitation and comparison of the peak luminescence of the three payload fusion proteins. Data are presented as mean; P values were determined by one-way ANOVA followed by Dunnett’s post hoc test.

We then extended ACCESS to a therapeutically relevant payload. Nanobodies are increasingly pursued as biologics for neurological diseases. NbSyn2, a nanobody against α-synuclein (α-syn), the aggregation-prone protein that is a pathological hallmark of Parkinson’s disease, may interrupt the cell-to-cell propagation of α-syn, but its delivery to the brain had not been evaluated *in vivo*^39^ (**Fig. 5e**). We expressed and purified NbSyn2-T29-1-HiBiT together with the non-targeting NbSyn2-LaM-4-HiBiT and vehicle-free NbSyn2-HiBiT controls (**Supplementary Fig. 16a**). As with GFP, the *in vitro* LgBiT reconstitution assay revealed a slight decrease in HiBiT accessibility for NbSyn2-T29-1-HiBiT (**Supplementary Fig. 16b**). Cell-based assays confirmed that the NbSyn2 payload left T29-1’s hTfR binding intact, albeit with elevated non-specific cell sticking of NbSyn2-LaM-4-HiBiT (**Fig. 5f**). Based on these two *in vitro* observations, we anticipated that the margin between NbSyn2-T29-1-HiBiT and the non-targeting NbSyn2-LaM-4-HiBiT would be narrower *in vivo* than with the GFP payload. This was indeed the case, yet NbSyn2-T29-1-HiBiT still produced a substantial bioluminescence increase (>4-fold) over both controls (**Fig. 5g-h, Supplementary Fig. 17**). Together, these experiments establish the modularity and robustness of ACCESS: the platform directly reports the brain delivery of cargo-bearing fusions, providing a rapid, non-invasive route to prioritize CNS-targeted biologics before committing to resource-intensive efficacy studies.

## Discussion

In this study, we addressed the need for non-invasive screening of protein brain delivery by establishing ACCESS, a platform based on split-luciferase complementation. We demonstrated that an mScarlet3-LgBiT reporter anchored via GPI_COBL9_ is efficiently displayed on neurons, enabling a sensitive bioluminescent readout after AAV transduction *in vivo*. Meanwhile, we established that C-terminal fusion of the 11-amino-acid HiBiT tag minimally perturbs candidate proteins while remaining accessible for luciferase complementation. Using a minimal mouse cohort, we rapidly screened BBB-penetrating nanobodies and characterized key pharmacological parameters, including dose-dependence and route of administration, within 2 weeks. We further assessed the brain delivery of nanobody-fused protein payloads. ACCESS thus offers a rapid, cost-effective method for the non-invasive assessment of brain exposure in preclinical models.

The specificity and reliability of ACCESS for screening the protein brain delivery is supported by several observations. The non-targeting LaM-4 nanobody and WT mice served as rigorous negative controls, demonstrating the target-dependent specificity. A competition assay and orthogonal brain-extraction quantification further confirmed that the bioluminescence reflects genuine, hTfR-specific brain penetration. The dose-dependent signal increase with Nbs indicates that the signal tracks the amount of the brain-penetrating agent. Besides, the platform’s ability to resolve comparable total uptake but distinct kinetics based on administration routes (r.o. versus i.v.) confirms that it reports dynamic biological transport rather than vascular trapping or substrate artifact. Although calibrating the ACCESS signal to absolute PK values across diverse candidates remains future work, the orthogonal agreement observed here establishes ACCESS as a robust, high-throughput complement to gold-standard tissue extraction for rapid *in vivo* screening of brain-targeted proteins.

During reporter development, we observed cell-type dependency in surface display. Signal peptides and anchors optimal in HEK293 cells appeared suboptimal in primary neurons. A broader screen of signal peptides and anchors within neurons may identify improved combinations. We also cannot exclude the possibility that the reporter is prone to aggregation and sequestered in the neuronal ER, a phenomenon often associated with red fluorescent proteins. In that case, screening alternative red fluorescent proteins or developing novel red-emitting luciferases could provide a viable solution.

A key advantage of ACCESS is the minimal size of the HiBiT tag. The 11-amino-acid peptide and short linker are unlikely to interfere with native protein function. Indeed, comparable peptide remnants (15–30 aa) are routinely tolerated in immunoPET agents prepared via Sortase A-mediated conjugation^40^. With anti-hTfR Nbs, we showed that a 9-amino-acid GS linker between the Nb and the HiBiT tag is sufficient to preserve the fused-Nb function and to prevent steric sequestration of HiBiT by the Nb scaffold. Larger proteins may require linker optimization, as suggested by the size-dependent HiBiT accessibility we observed for GFP- and NbSyn2-fused constructs (**Supplementary Figs. 14b and 16b**), but this process should be straightforward given the tag’s minimal size. Importantly, because every candidate is benchmarked *in vitro* for both target binding and LgBiT reconstitution before imaging, such construct-specific factors are identified and quantified in advance, allowing the ACCESS readout to be interpreted and, where needed, normalized. Looking ahead, advances in protein structure prediction could enable *in silico* assessment of HiBiT-tag accessibility in fusion proteins, further streamlining linker design^41^.

Mechanistically, ideal TfR-targeting vehicles should bind tightly at physiological pH but dissociate within the acidic endosomes, a pH-dependent release mechanism critical for transcytosis. Our *in vitro* characterization (**Fig. 2d**) indicated that the tested nanobodies retain binding at acidic pH, suggesting that this property is not yet fully optimized, leaving room for further engineering to enhance transcytosis efficiency.

Notably, direct *in vivo* screening of in-brain transport efficiency provides indispensable evidence, as *in vitro* characterization alone often fails to predict *in vivo* efficacy. For example, the optimal affinity for anti-TfR binders remains debated^14,36,42^. High-affinity binders may fail to escape endosomal degradation or may downregulate the receptor *in vivo*. The BBB’s dynamic pH gradients and physiological complexity are also difficult to recapitulate *in vitro*. While models such as transwell assays or organoids offer valuable insights, they cannot reproduce the systemic complexity of a living organism, such as serum-proteome interference and absorption, distribution, metabolism, and excretion (ADME) processes^43,44^. ACCESS therefore adds a critical *in vivo* dimension for evaluating brain-targeted proteins.

Intriguingly, although total exposure was comparable between r.o.- and i.v.-administration, the i.v. cohort exhibited slower and sustained uptake kinetics. Anatomically, tail-vein injection passes through the liver before reaching the brain, whereas the retro-orbital sinus drains into the cavernous sinus, potentially offering a more direct route to the cerebral vasculature^45^. A previous Group B Streptococcus study similarly found that r.o. inoculation produced an earlier rise in brain bacterial burden, with no difference at later timepoints^46^. Alternative explanations, such as procedure-induced stress with tail vein injection, may also contribute. Because kinetic variation may be agent-dependent, further investigation is warranted. Importantly, such comparative studies, which were previously resource-intensive, are now readily facilitated by ACCESS.

ACCESS is broadly generalizable. Although many TfR-binding "Trojan horse" vehicles exist, head-to-head comparisons are lacking due to the inconvenience of conventional biochemical assays. ACCESS enables such comparative, quantitative studies. Beyond TfR, the platform is adaptable to other RMT targets, such as the low-density lipoprotein receptor (LDLR), insulin receptor (IR) or insulin-like growth factor 1 receptor (IGF1R)^9,47^. Beyond molecular vehicles, ACCESS is equally applicable to alternative modalities, such as focused-ultrasound (FUS)-mediated BBB disruption, nanoparticles, and exosomes^8^. Although we prioritized cortical exposure in this work, other region-specific or organ-specific delivery dynamics are achievable by selecting injection sites or promoters. Furthermore, the reporter could be knocked into the genome via Cre/LoxP for cell-type-specific expression. Finally, the platform is scalable to rats or non-human primates, where in vivo BLI is established, broadening its translational utility^48^.

In summary, we established an *in vivo* BLI platform for rapid screening of brain delivery efficiency to support CNS drug development. This study offers a valuable translational paradigm (**Fig. 5**): a protein of interest can be fused to candidate vehicles with the minimal HiBiT tag, verified *in vitro* for functional integrity, and screened in ACCESS reporter-expressing animals. We believe that ACCESS offers a unique route to non-invasively evaluate brain exposure, paving the way for the accelerated discovery of next-generation neurotherapeutics.

## Materials and methods

### Molecular cloning

DNA primers were synthesized by Sangon Biotech (Shanghai, China). PCR amplification used Phusion™ Plus PCR Master Mix (Thermo Fisher Scientific, F631L) with primers containing ∼20-bp overlaps (20 μL reactions, 500 nM primers; annealing 60 °C, 10 s; extension 72 °C, 15–30 s per kilobase; 33 cycles). Multiple fragments were assembled by overlap-extension (SOE) PCR: a primer-free assembly stage (18 μL, annealing 60 °C for 10 s, extension 72 °C for 15–30 s per kilobase, 15 cycles), after which 500 nM primers were added for a further 30 cycles. PCR products and restriction digests (enzymes from Thermo Fisher Scientific) were purified by preparative agarose gel electrophoresis and a Gel Purification Kit (TIANGEN, DP219-03). Inserts were cloned into linearized vectors using the ClonExpress Ultra One Step Cloning Kit V2 (Vazyme, C116-02). Plasmids were prepared with a FastPure Plasmid Mini Kit (Vazyme, DC201) and verified by Sanger sequencing (Sangon or BioSune, Shanghai, China). Following this protocol, the LgBiT, NLuc, mScarlet3-LgBiT, and mScarlet3-NLuc constructs were assembled into pcDNA3.1 (Invitrogen) for the cell-surface ACCESS reporter. All other constructs were generated identically unless otherwise noted.

### Virus packaging

PDGFR_TM-SGZ or GPI_COBL9_ combined with mScarlet3-NLuc or mScarlet3-LgBiT were cloned into pAAV under the hSyn promoter, purified with an EndoFree Mini Plasmid Kit (TIANGEN, DP123-03), and sent to OBIO Technology Corp (Shanghai, China) for AAV2/9 production and titering. AAV2/9-hSyn-mScarlet3-LgBiT-PDGFR_TM-SGZ (1.40 × 10¹³ v.g. ml⁻¹), AAV2/9-hSyn-mScarlet3-LgBiT-GPI-COBL9 (1.16 × 10¹³ v.g. ml⁻¹), AAV2/9-hSyn-mScarlet3-NLuc-PDGFR_TM-SGZ (2.66 × 10¹³ v.g. ml⁻¹), and AAV2/9-hSyn-mScarlet3-NLuc-GPI-COBL9 (1.16 × 10¹⁴ v.g. ml⁻¹) were aliquoted and stored at −80 °C.

### Protein preparation

For ACCESS-based functional assays, the extracellular domain of human transferrin receptor (hTfR ECD; amino acid residues 89–760) was cloned into pcDNA3.4 containing a C-terminal His tag and verified by Sanger sequencing. The plasmid was transfected to Expi293F suspension cells at the logarithmic growth phase using polyethylenimine (OPM Biosciences, AC504138). Transfected cells were maintained at 37 °C in a shaking incubator. Cell culture supernatants were harvested 5 days post-transfection, when cell viability dropped below a predefined threshold. Cells and debris were removed by centrifugation (4000 rpm for 20 min at 4 °C) and filtration. The clarified supernatant was incubated with pre-equilibrated Ni²⁺–NTA affinity chromatography to capture the His-tagged hTfR ECD protein. The hTfR ECD was eluted with elution buffer (PBS, pH 7.4, 1 M NaCl, 250 mM imidazole), buffer-exchanged into PBS, and analyzed by SDS–PAGE. Protein concentration was determined by absorbance at 280 nm.

For bacterial expression, sequences encoding HiBiT-fused proteins, NLuc-fused nanobodies, untagged nanobodies, and LgBiT were cloned into pET-28a or pCold vectors as above and expressed in *Escherichia coli* Rosetta (Sangon, B528416-0010) or other strains as indicated. Cultures were grown in LB at 37 °C to OD₆₀₀ 0.6–0.8; expression was induced with 0.2 mM IPTG (pET-28a: 16 h, 16 °C; pCold: 24 h, 15 °C). Cells were harvested, resuspended in lysis buffer (50 mM Tris-HCl, pH 8.0, 150 mM NaCl) with protease-inhibitor cocktail (1:100; Yeasen, 20124) and, for His₆-tagged proteins, 20 mM imidazole, and lysed (TieChui E. coli lysis buffer; ACE, BR0005-02). Lysates were clarified (12,000 × g, 20 min, 4 °C) and His₆-tagged proteins captured on Ni²⁺–NTA, washed (50 mM Tris-HCl, pH 8.0, 150 mM NaCl, 20 mM imidazole), and either eluted (300 mM imidazole) or, where a tag-free product was required, subjected to on-column cleavage overnight at 4 °C with TEV (Smart-Lifesciences, SLP00601), HRV 3C (Sangon, C510303-0001), thrombin (bersee, B1016), or SUMO protease (Smart-Lifesciences, SLP00700), as indicated. Residual thrombin was removed by heparin affinity chromatography (Sangon, C600941-0005) and proteins desalted into PBS. Purified proteins were analyzed by SDS–PAGE, concentrated as needed, and used immediately or flash-frozen and stored at −80 °C.

### Cell culture and transfection

HEK293 cells (ATCC CRL-1573) were cultured in DMEM (Gibco, C11995500BT) with 10% FBS (OriCell, FBSST-01033) and 1% penicillin/streptomycin (Gibco, 15140122) at 37 °C, 5% CO_2_, and confirmed mycoplasma-free; viability and counts were assessed with an automated counter (RWD, C100-SE/C100). For imaging, cells were seeded at 5 × 10^4^ per well on Matrigel-coated coverslips (Corning, 354234; 37 °C, 30 min) in 24-well plates. After 12–24 h, medium was replaced with DMEM + 2% FBS. Transfection used 100 ng DNA and Lipofectamine 2000 (Invitrogen, 11668019), each in 25 µl Opti-MEM, combined and incubated 5 min before addition. Imaging was performed 36–48 h post-transfection to ensure complete expression.

### Primary neuronal culture and viral transduction

The neuron preparation procedures were in accordance with the guidelines of the Institutional Animal Care and Use Committee (IACUC), Fudan University. Primary hippocampal cultures were prepared from newborn mice of both sexes (mixed). Within 24 h of birth, mice were anesthetized on ice slurry, decapitated, and hippocampi dissected. Dissociated cells were plated on glass coverslips in MEM with 0.5% glucose, 0.02% NaHCO₃, 0.1 mg ml⁻¹ transferrin, 10% Fetal Select bovine serum (Atlas Biologicals, FS-0500-AD), 2 mM L-glutamine, and 25 μg ml⁻¹ insulin. After ∼24 h, medium was exchanged for growth medium (as above but 5% Fetal Select serum, 2% B-27 (Thermo Fisher, 17504044), and 0.5 mM L-glutamine). Around DIV3, 50–75% of the medium was exchanged for growth medium with 4 μM AraC to suppress glia. On DIV4, AAV2/9-hSyn-mScarlet3-LgBiT-PDGFR-SGZ and AAV2/9-hSyn-mScarlet3-LgBiT-GPI_COBL9_ (>10⁹ v.g. ml⁻¹) was added gently to each well. Imaging was performed at DIV15–19.

### Confocal fluorescence imaging of HEK293

For immunofluorescent analysis of protein localization, cells were fixed with 4% formaldehyde (Sangon, E672002), permeabilized with 0.1% Triton X-100 (Sangon, A110694), and mounted in Antifade Mounting Medium with DAPI (Beyotime, P0131). Slide edges were sealed with nail varnish. Images were acquired on an Olympus FV3000 with a 60×/1.42 NA objective.

### Live-cell bioluminescence imaging of primary neurons

Neurons on coverslips were incubated with 1 μM HiBiT peptide (Sangon) in 24-well plates (37 °C, 1 h) to complement cell-surface LgBiT, washed three times with PBS, transferred to a 3D-printed imaging chamber, and covered with 500 μl PBS. Immediately before imaging, residual liquid was aspirated and 50 μl furimazine substrate (Promega, N2012) added onto the cells under the objective. Images were acquired in the dark (Lumi channel, no filter) on an Olympus IX83 with a 40× objective, 50 s exposure.

### In vitro bioluminescence complementation activity

For HiBiT-fused nanobodies and payloads, 70 μL PBS (pH 7.4), 10 μL purified LgBiT (100 nM final), and 10 μL HiBiT-fused protein (10 or 1 nM final) were added sequentially to low-binding white 96-well plates (Corning Costar). Luminescence was initiated with 10 μL Nano-Glo substrate (Promega, N1120; diluted 1:100 in Nano-Glo buffer/PBS(1:1)) and recorded on a Varioskan ALF microplate reader (Thermo Fisher) at 1-min intervals for 16 frames; peak values were used for analysis. This recording protocol was used for all in vitro luminescence assays below unless noted.

### pH-dependent hTfR binding

Purified hTfR ECD (2 μg ml⁻¹ in PBS, pH 7.4; 50 μL per well) was immobilized on high-binding white 96-well plates (Corning Costar) overnight at 4 °C, with PBS-coated wells as blanks. Plates were washed three times with PBST (PBS containing 0.05% Tween-20, v/v), blocked with 3% MPBS (PBS containing 3% non-fat milk, w/v; 37 °C, 1 h), and washed three times. HiBiT-fused nanobodies diluted in 1% MPBS at pH 5.5 or 7.4 were incubated with immobilized hTfR ECD (37 °C, 1.5 h), then washed three times with PBST at the corresponding pH. LgBiT (20 nM, 50 μL) was added (37 °C, 45 min). After removal, 100 μL Nano-Glo substrate (Promega, N1120; 1:1,000; by mixing 1 μL substrate with 49 μL Nano-Glo buffer and 950 μL PBS) was added and luminescence recorded as above.

### Cell-based specificity validation

hTfR ECD was cloned into pcDNA3.1 for cell-surface presentation. HEK293 cells in white 96-well plates (5 × 10⁴ per well) were transfected with hTfR ECD plasmid (100 ng per well) as above, with empty pcDNA3.1 as negative control. Twenty-four hours later, cells were washed once with PBS and incubated with HiBiT-fused anti-hTfR nanobodies, payload fusions, or non-targeting controls (100 nM, 100 μL; 37 °C, 2 h), washed, incubated with LgBiT (100 nM, 100 μL; 37 °C, 45 min), and washed again. Luminescence was initiated with Nano-Glo substrate (Promega, N1120; 1:1,000, 100 μL) and recorded as above.

### In vivo bioluminescence imaging: general parameters and substrate dosing

All animal procedures were approved by the Fudan University IACUC (approval 202204018S). In vivo BLI was performed on an IVIS Spectrum CT system (binning = 8; exposure, auto), imaging over 15 min at 1 min per frame; for each mouse, signal was quantified separately from a brain region of interest (ROI) and from the whole body, and peak luminescence was used for analysis. These were the standard BLI parameters throughout, unless otherwise specified in figure legends or text. The luciferase substrate cephalofurimazine-9 (CFz-9; Promega) was freshly dissolved before use in 100 mM Tris buffer, pH 8.0. One reference dose per mouse was defined as 0.43 mg (1.05 μmol) CFz-9 with 3 mg poloxamer-407 (P-407) in 100 μL. Throughout, CFz-9 was administered intraperitoneally as the indicated fraction of this reference dose (2/3, 1/3, 1/4, or 1/6), specified per experiment.

### In vivo BLI of full-length NLuc-fused anti-hTfR Nbs

To assess in vivo binding, male hTfR knock-in mice (hTfR tg, 4 months) and male WT BALB/c mice (3 months; GemPharmatech) had the head fur depilated, were anesthetized with isoflurane, and received 100 μL T29-1-NLuc or LaM-4-NLuc (1.4 mg kg^-1^ in sterile PBS) via retro-orbital injection. CFz-9 was given at one-third of the reference dose (Fig. 2f,g).

### Stereotaxic AAV injection and comparison of display strategies

Under sterile conditions, 8-week-old female WT mice (BALB/c and C57BL/6) were anesthetized with isoflurane and secured in a stereotaxic frame (RWD Life Science). The scalp was shaved, disinfected with 70% ethanol, and incised at the midline to expose the skull. AAV vectors in sterile PBS were injected into the right hemisphere (250 nL total, 60 nL min^-1^) at coordinates relative to bregma: lateral −1.5 mm, anterior −1.10 mm, ventral −1.50 mm (primary motor cortex, M1). Constructs were AAV2/9-mScarlet3-NLuc-PDGFR-SGZ or -GPI-COBL9 (1 × 10^12^ vg ml^-1^). The needle was held for 5 min before suturing. To test high-dose enhancement, separate cohorts of adult female C57BL/6 mice received 2.5× or 5× AAV2/9-mScarlet3-NLuc-GPI-COBL9. Six weeks later, mice received CFz-9 at two-thirds of the reference dose (Supplementary Fig. 5) and were imaged with the standard parameters, except that display-strategy comparisons in C57BL/6 mice were imaged for 10 min at 1 min per frame. Brain-ROI signal was background-subtracted using a dorsal reference area; peak values were used for analysis.

### Brain tissue sections

Virus-injected mice were perfused with PBS (Sangon, E607008-3000) then 4% PFA (Sangon, E672002-0500). Brains were post-fixed overnight at 4 °C. Coronal sections of 50 μm thickness were prepared using a vibrating microtome (Leica VT1200S) and collected in 24-well plates containing PBS for storage. Coronal sections were mounted on adhesive slides (CITOTEST, 80312-3161-16), air-dried, mounted with antifade medium (Beyotime, P0131), coverslipped (CITOTEST, 80340-3610), and sealed with nail polish. After drying, the slides were stored in slide holders at 4 °C. Images were acquired on Olympus VS200 and FV3000 (60×) microscopes.

### In vivo ACCESS assessment of brain delivery, dose-dependence, and administration route

Using the stereotaxic protocol above, AAV2/9-mScarlet-LgBiT-GPI_COBL9_ was delivered into 4-month-old female hTfR tg and 8-week-old female WT BALB/c mice (GemPharmatech). Six weeks later, mice received 100 μL of an anti-hTfR or LaM-4 nanobody (0.5 mg kg^-1^ in sterile PBS) by retro-orbital injection, and were imaged 1.5 h and/or 4 h later with the standard parameters. For the proof-of-concept comparison (T29-1, T30-1, LaM-4), CFz-9 was given at two-thirds of the reference dose. For dose-dependence, hTfR tg mice received T30-1 at 0.5 vs. 1.6 mg kg⁻¹ (same substrate dose).

For screening the remaining panel and testing administration route, ACCESS reporter-expressing mice were prepared as above using 4-month-old male hTfR tg and 7-week-old male WT BALB/c mice. For rapid screening (T29-1, T36-2, T10-1, T3-1), CFz-9 was given at one-quarter of the reference dose. For route comparison, hTfR tg mice received T29-1 by retro-orbital or lateral tail-vein injection and were imaged 1, 2, 4, and 6 h later (same substrate dose).

### In vivo ACCESS-based assessment of the full kinetic profile and blocking assay

ACCESS reporter-expressing mice were prepared as described above, using 11-week-old male hTfR tg mice (GemPharmatech). Five weeks after AAV injection, each mouse received a retro-orbital injection of 100 μL T29-1-HiBiT at one of three doses (0.2, 0.5, or 1.5 nmol; ∼0.15–1.0 mg/kg in sterile PBS). To establish the time-course of BBB penetration, bioluminescence imaging was performed at 0.5, 1.5, 3.5, 6.5, and 24 h after protein injection. For each acquisition, CFz-9 was injected intraperitoneally at one-third of the reference dose.

### In vivo ACCESS assessment of the full kinetic profile and blocking assay

ACCESS reporter-expressing mice (11-week-old male hTfR tg) were prepared as above. Five weeks after AAV injection, each mouse received 100 μL T29-1-HiBiT at 0.2, 0.5, or 1.5 nmol (∼0.15–1.0 mg kg^-1^ in sterile PBS) by retro-orbital injection, and was imaged at 0.5, 1.5, 3.5, 6.5, and 24 h; CFz-9 was given at one-third of the reference dose per acquisition. For blocking, the same cohort was co-injected intravenously with 100 μL containing T29-1-HiBiT (0.17 mg kg^-1^) and an untagged blocking nanobody (T29-1 at 1.35 mg kg^-1^ or LaM-4 at 1.24 mg kg^-1^; ∼9-fold molar excess), then imaged as above.

### In vivo ACCESS assessment of payload (GFP and NbSyn2) fusion delivery

ACCESS reporter-expressing mice (11-week-old male hTfR tg) were prepared as above. Three weeks after AAV injection, mice received sequential retro-orbital injections (100 μL PBS, 3-day intervals) of GFP-LaM-4-HiBiT (1.3 mg kg^-1^), GFP-HiBiT (0.9 mg kg^-1^), or GFP-T29-1-HiBiT (1.3 mg kg^-1^), imaged 1.5 h and 4 h later with CFz-9 at one-sixth of the reference dose. The same cohort then received NbSyn2-LaM-4-HiBiT (0.9 mg kg^-1^), NbSyn2-HiBiT (0.5 mg kg^-1^), or NbSyn2-T29-1-HiBiT (0.9 mg kg^-1^) on the same schedule and substrate dose.

## Orthogonal biochemical quantification of target proteins in the brain

### Serum Collection

At designated times post-injection, 9-month-old male hTfR tg mice were deeply anesthetized with Zoletil 50 (20 mg kg^-1^) and xylazine hydrochloride (8 mg kg^-1^). Blood was collected by cardiac puncture, clotted (30 min, RT), and centrifuged (2,000 × g, 10 min, 4 °C); serum was stored at −80 °C.

### Brain Tissue Homogenization

Mice were transcardially perfused with ice-cold saline; brains were excised, weighed, immersed in three volumes of RIPA buffer (Solarbio, R0010), and homogenized using a tissue grinder (70 Hz, 30 s × 3 cycles). Homogenates were centrifuged (12,000 rpm, 10 min, 4 °C) and supernatants stored at −80 °C.

### Standard Curve and Quantitation

T29-1-HiBiT and LaM-4-HiBiT were serially diluted in WT brain homogenate or serum (e.g., 0, 0.05, 0.4, 2, 10 nM). Luminescence was measured with the Nano-Glo HiBiT Lytic Detection System (Promega, N3030) according to the manufacturer’s instructions and recorded as above. A linear standard curve was constructed by plotting the bioluminescence intensity against the known concentrations of the respective reference proteins. The absolute protein amounts in the test samples harvested from hTfR tg mice post-injection were subsequently quantified by interpolation from the linear regression line.

### Statistics

Student’s t test, one-way analysis of variance (ANOVA) with Tukey’s post-hoc test were performed in GraphPad Prism version 9.0.0 (Dotmatics). Outliers were identified using the ROUT method (Q = 1%) implemented in GraphPad Prism and were subsequently excluded from further statistical analyses (Supplementary Fig. 9; corresponding nanobodies: T29-1 and T10-1 in Balb/c WT mice).

## Author contributions

Y.H., Q.W. and Y.S. designed the research. J.Z. performed molecular cloning and protein preparation. D.H. performed confocal fluorescence imaging and live-cell bioluminescence imaging. Q.W. and Y.H. performed in vitro characterization assays. Y.H. and Q.W. conducted animal experiments. Q.Q. discussed the data and revised the manuscript. T.Y. and C.L. prepared anti-hTfR nanobodies and hTfR ECD proteins. C.G., H.W. and W.Z. prepared luciferase substrates for in vitro and in vivo studies. Y.H., D.H., J.Z. and Y.S. wrote the manuscript. C.L., H.S. and Y.S. supervised the study, reviewed and edited the manuscript. All authors reviewed the paper.

## ACKNOWLEDGEMENTS

We thank Shiyu Zhang from the Dr. Chao Tan’s Laboratory (ITBR, Fudan University) for her assistance with primary neuronal culture and viral transduction experiments. We thank Wanqiu Li from the Dr. Peng Yuan’s Laboratory (ITBR, Fudan University) for her assistance in constructing the cell-surface ACCESS reporter used in this study. We thank Dexin Xu (Eukaryotic Expression Platform, Institutes of Biomedical Sciences, Fudan University) for assistance with hTfR protein preparation. Illustrations were created using BioRender.com. This work is supported by grants from National Natural Science Foundation of China (Grant No. 8250101558 to C.L., Grant No. 22407026 to Y.S.).

## Conflict of interests

The authors declare the following competing interests: Y.S., Y.H., Q.W. and J.Z. are coinventors on a patent application describing the ACCESS strategy. C.L. and T.Y. are coinventors on a patent application describing anti-hTfR nanobodies. C.G., H.Y. and W.Z. are employees of Promega Corporation.

