## Supplementary Information for "A split-luciferase platform for rapid in vivo screening of blood-brain barrier penetrating proteins"

**Contents**

Supplementary Figures:

Fig. S1 | **Screening signaling peptides and anchoring domains**.

Fig. S2 | **HiBiT-tagged nanobodies expression and purification.**

Fig. S3 | **Justification of the standardized linker design.**

Fig. S4 | **In vivo BLI of NLuc-fused Nbs in hTfR tg and WT BALB/c mice.**

Fig. S5 | **In vivo comparison of membrane-anchoring strategies and dose-dependence of ACCESS reporter expression in the mouse brain.**

Fig. S6 | **Bioluminescence images from all the mice used in Fig. 3b–d**.

Fig. S7 | **T29-1 blocking assay.**

Fig. S8 | **Standard curves for the conventional biochemical quantitation of HiBiT-fused Nbs in mouse tissues**

Fig. S9 | **Screening of hTfR-targeting nanobodies.**

Fig. S10 | **In vivo bioluminescence profiles of HiBiT-tagged T29-1 and T30-1.**

Fig. S11 | **Time-course analysis of HiBiT-tagged T29-1, T36-2, T10-1, and T3-1.**

Fig. S12 | **Bioluminescence images from all the mice used in Fig. 4a-d.**

Fig. S13 | **Time-course analysis of HiBiT-tagged T29-1 following different administration routes**.

Fig. S14 | **In vitro characterization of GFP payload fusions.**

Fig. S15 | **Bioluminescence images from all the mice used in Fig. 5c,d.**

Fig. S16 | **In vitro characterization of NbSyn2 payload fusions.**

Fig. S17 | **Bioluminescence images from all the mice used in Fig. 5g,h.**

Supplementary Notes:

Supplementary Note 1 | **Cytoplasmic expression and purification of HiBiT-fused Nanobodies.**

Supplementary Note 2 | **Comparison of linkers between HiBiT tag and Nbs.**

References

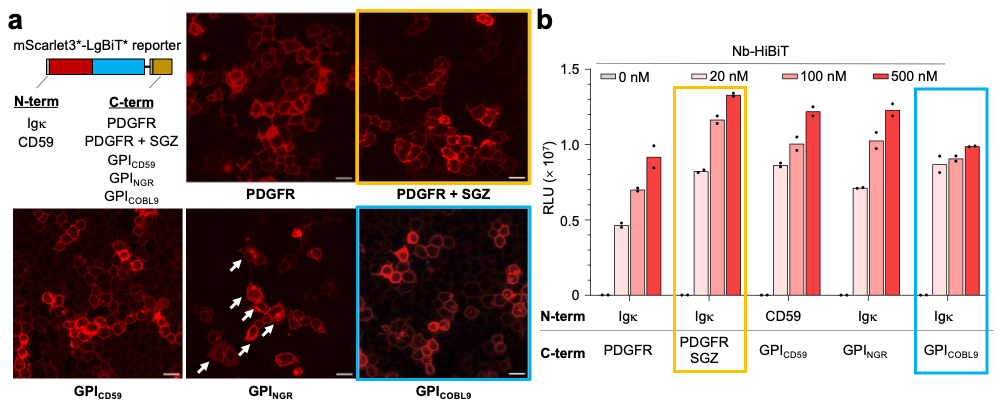

**Supplementary Fig. 1** **Screening signaling peptides and anchoring domains**. **a**, Design of the mScarlet3*–LgBiT*–based ACCESS reporter and representative confocal fluorescence images showing cell-surface localization achieved using different N-terminal signal peptides and C-terminal membrane-anchoring strategies. Asterisk (*) indicated point mutations installed to improve BRET efficiency between mScarlet3 and LgBiT. Scale bar, 20 μm. **b**, Quantification of cell-surface–displayed ACCESS reporter activity measured by bioluminescence following incubation with increasing concentrations of HiBiT-tagged nanobody. Relative light units (RLU) are shown for reporters containing the indicated N-terminal signal peptides and C-terminal anchoring motifs.

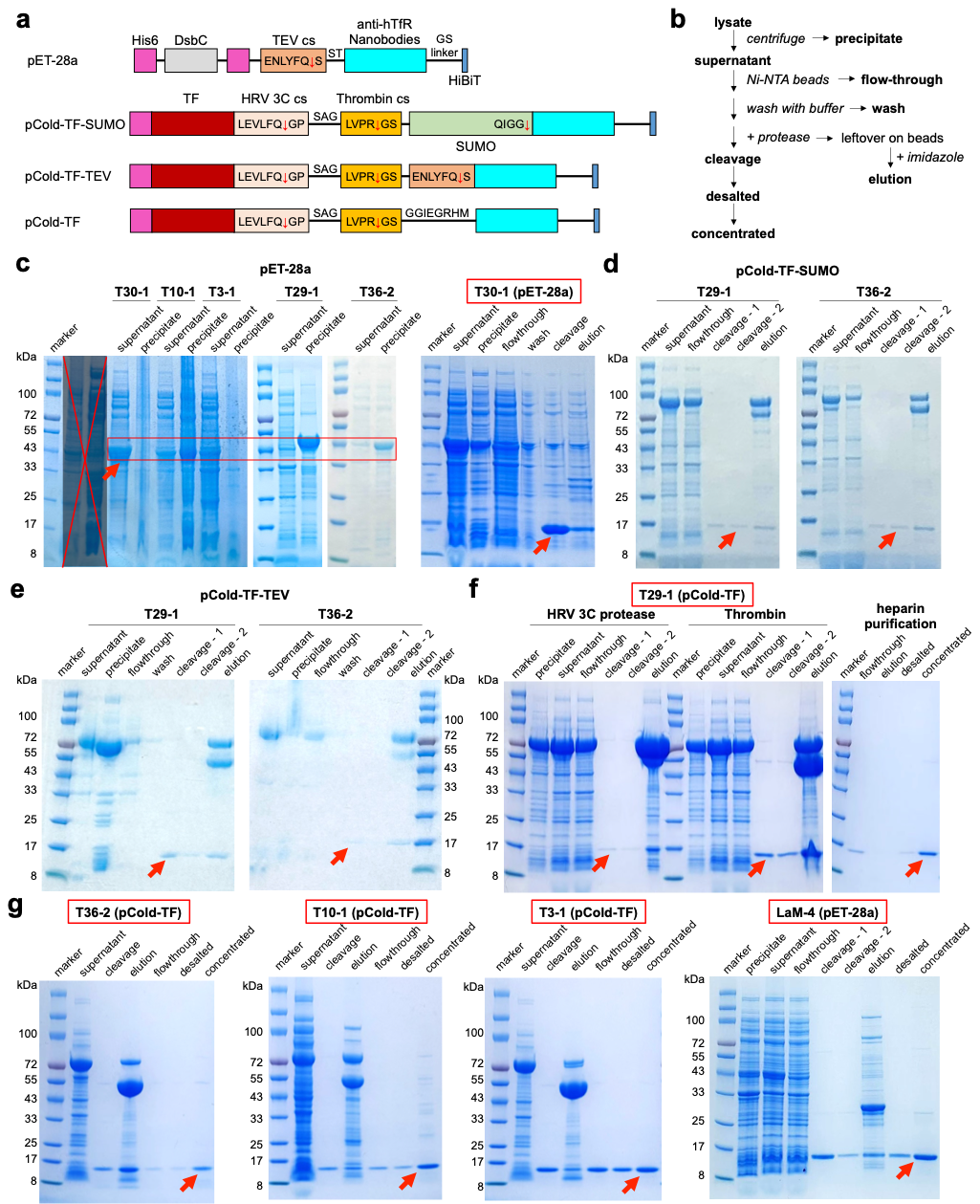

**Supplementary Fig. 2 HiBiT-tagged nanobodies expression and purification. a**, Schematic diagrams of expression constructs used for producing HiBiT-tagged nanobodies in *E. coli*. **b**, Workflow of nanobody purification using Ni–NTA affinity chromatography. **c**, SDS–PAGE analysis of expression and solubility of representative constructs expressed from pET-28a vectors. The expected molecular weight of the target nanobody is indicated by arrows. **d**, SDS–PAGE analysis of purification of T29-1 and T36-2 nanobodies expressed from the pCold-TF-SUMO vector. Arrows indicate the HiBiT-tagged nanobody bands. **e**, SDS–PAGE analysis of purification of T29-1 and T36-2 nanobodies expressed from the pCold-TF-TEV vector, showing limited recovery of cleaved nanobodies. **f**, Comparison of HRV 3C protease– and thrombin-mediated cleavage strategies for T29-1 expressed from the pCold-TF vector, followed by heparin-based purification. Arrows indicate the target nanobody bands. **g**, SDS–PAGE analysis of optimized purification outcomes for selected constructs, including T36-2, T10-1, and T3-1 expressed from pCold-TF vectors, and LaM-4 expressed from pET-28a. Arrows indicate the final purified HiBiT-tagged nanobodies.

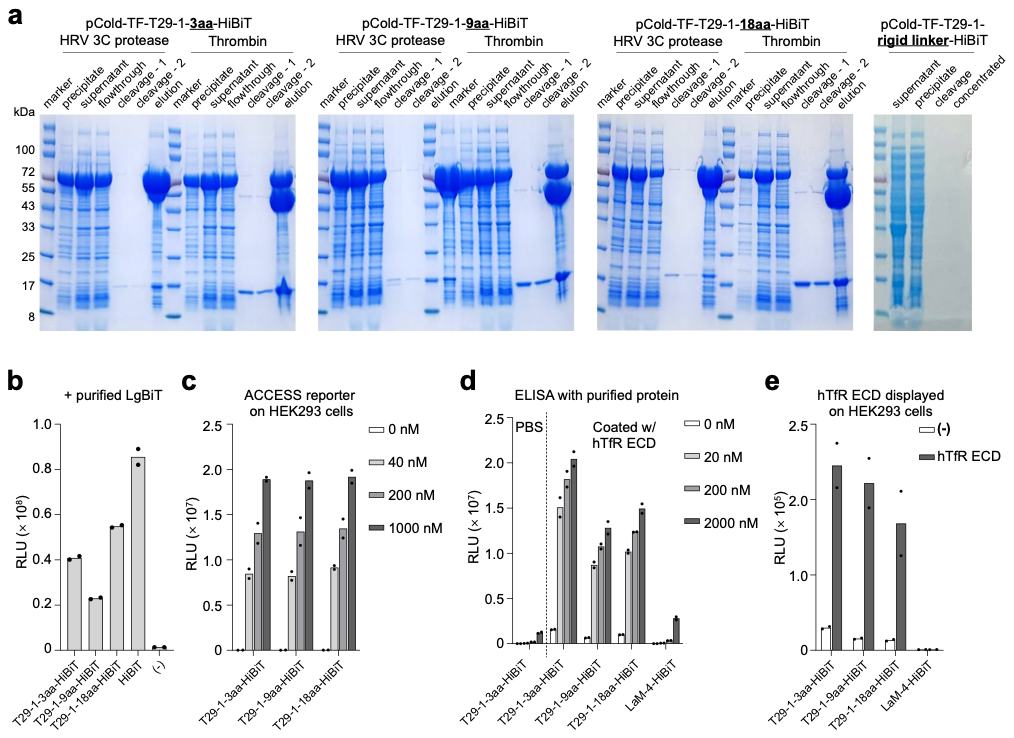

**Supplementary Fig. 3 Justification of the standardized linker design.** **a**, SDS–PAGE analysis of expression and purification of T29-1 nanobodies fused with HiBiT via flexible linkers of different lengths, or via a rigid linker, using the pCold-TF expression system. **b**, In vitro bioluminescence generated by complementation of purified HiBiT-tagged T29-1 nanobodies with purified LgBiT protein. **c**, Bioluminescence signals measured on HEK293 cells expressing the ACCESS reporter following incubation with increasing concentrations of HiBiT-tagged T29-1 with different linker lengths. **d**, ELISA-based bioluminescence assay using purified HiBiT-tagged nanobodies on microwell plates coated with hTfR ECD. PBS-coated wells serve as negative controls. **e**, Cell-based binding specificity of HiBiT-tagged T29-1 to HEK293 cells displaying hTfR ECD on the cell surface, assessed by bioluminescence.

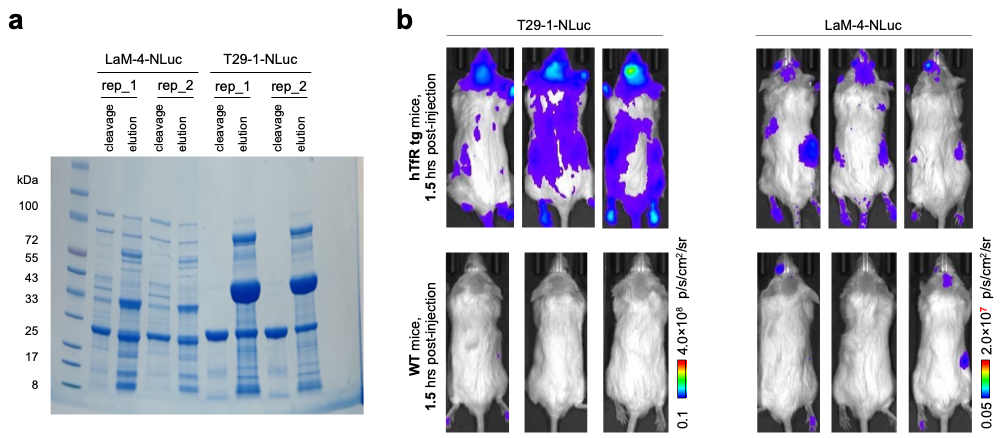

**Supplementary Fig. 4 In vivo BLI of NLuc-fused Nbs in hTfR tg and WT BALB/c mice. a,** SDS–PAGE analysis of the purified T29-1-NLuc and LaM-4-NLuc fusion proteins. **b**, Bioluminescence images of all mice included in the analyses in **Fig. 2f,g**.

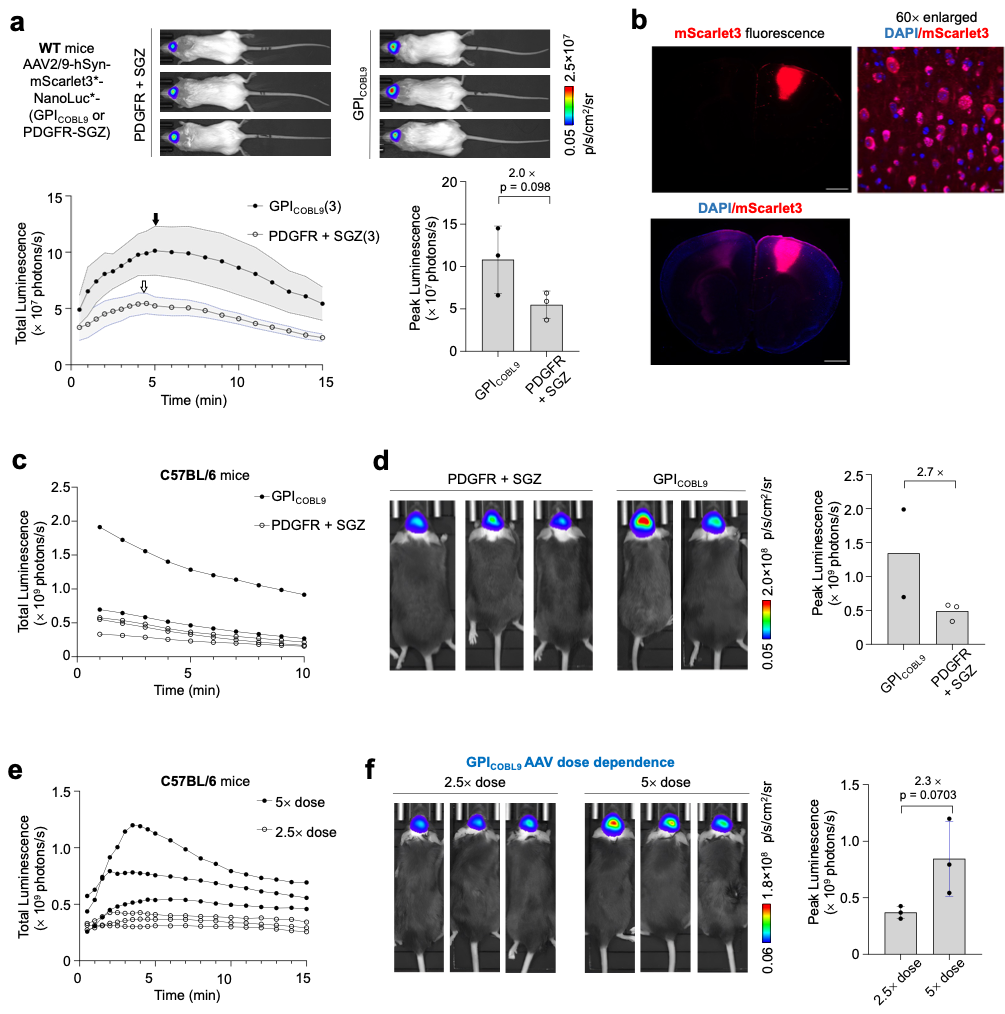

**Supplementary Fig. 5 In vivo comparison of membrane-anchoring strategies and dose-dependence of ACCESS reporter expression in the mouse brain. a**, Comparison of anchoring strategies in BALB/c WT mice expressing the ACCESS reporter anchored via PDGFR+SGZ or GPI-COBL9. Top, bioluminescence images at peak signal intensity after CFz-9 injection; bottom, time-course luminescence curve after CFz-9 injection and quantification of peak signals. GPI-COBL9 was selected for subsequent in vivo imaging. Scale bars, left, 1mm; right, 20 μm. **b**, Ex vivo fluorescence imaging of brain sections showing mScarlet3 reporter expression (red); nuclei counterstained with DAPI (blue). Right, 60× enlarged view of the boxed region. **c,d**, Anchoring-strategy comparison in C57BL/6 mice: time course of total bioluminescence (**c**) and peak-signal images with quantification (**d**). **e,f**, Dose-dependence of GPI-COBL9 reporter expression in C57BL/6 mice: time course at the indicated AAV doses (**e**) and peak-signal images with quantification (**f**). Data are presented as mean ± s.e.m. (shaded area for time courses); P values were determined by two-tailed unpaired Student's t-tests.

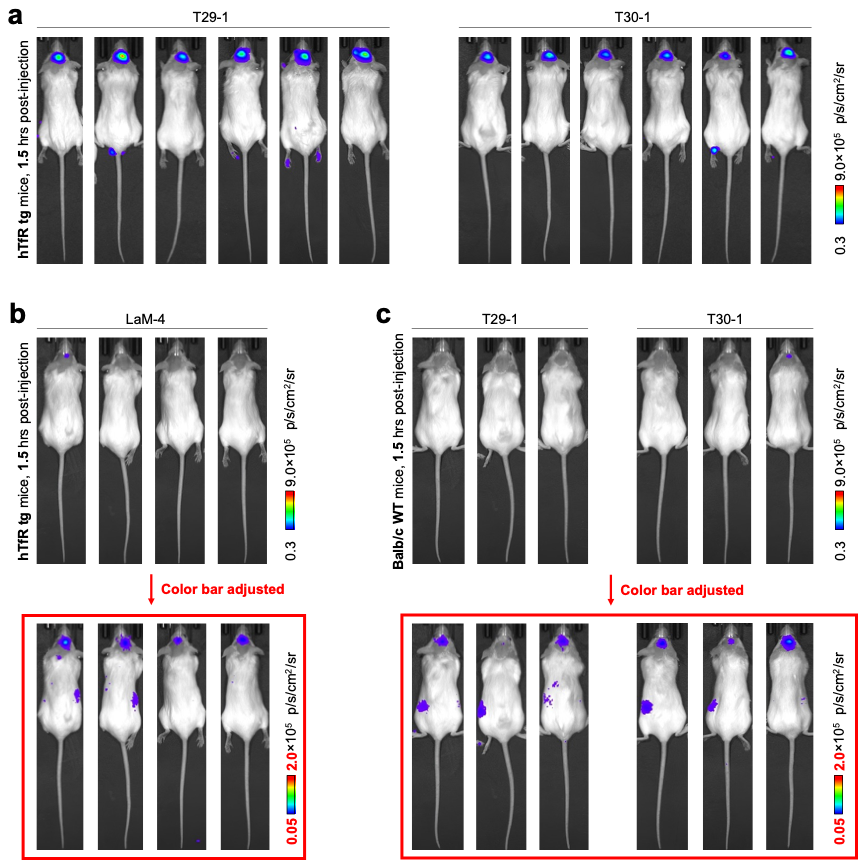

**Supplementary Fig. 6** **Bioluminescence images from all the mice used in Fig. 3b–d**.

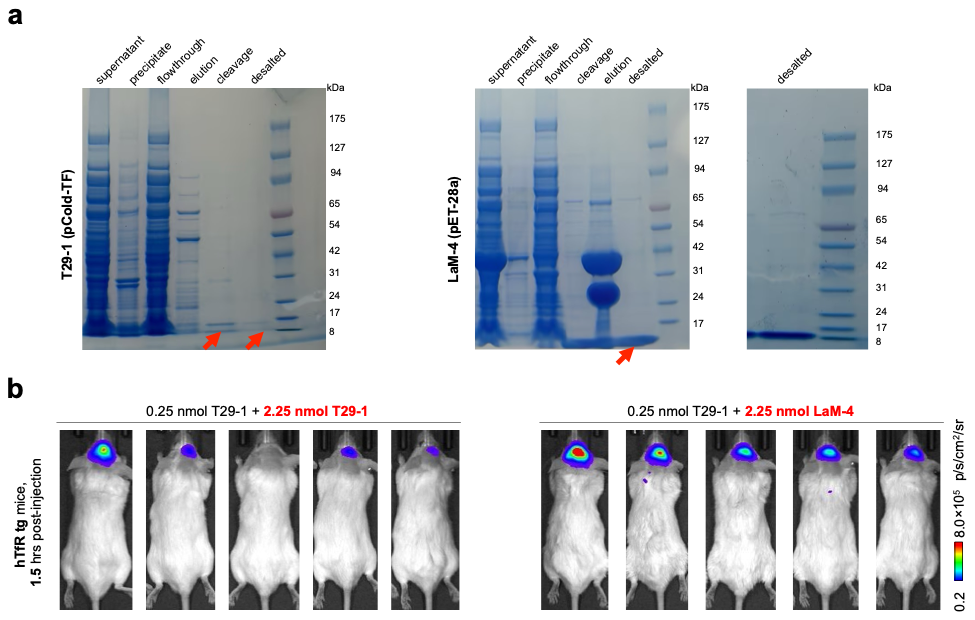

**Supplementary Fig. 7 T29-1 blocking assay.** **a**, SDS–PAGE analysis of the purified untagged T29-1 and LaM-4 blocking Nbs. **b**, Bioluminescence images of all mice included in the analyses in **Fig. 3e**.

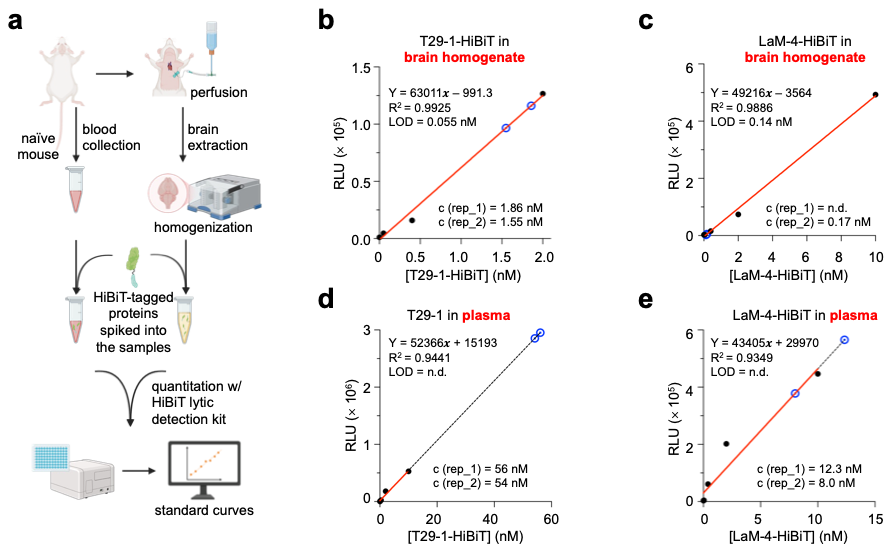

**Supplementary Fig. 8 Standard curves for the conventional biochemical quantitation of HiBiT-fused Nbs in mouse tissues. a**, Schematic of the experimental design for generating the standard curves. **b–e**, Standard curves of T29-1-HiBiT and LaM-4-HiBiT in brain homogenate and plasma. Measured data points (black) are the mean of three technical replicates; fitted curves are shown in red. Blue points indicate the measured luminescence from the tissue samples (2 biological replicates), mapped onto the fitted curves to determine their concentrations.

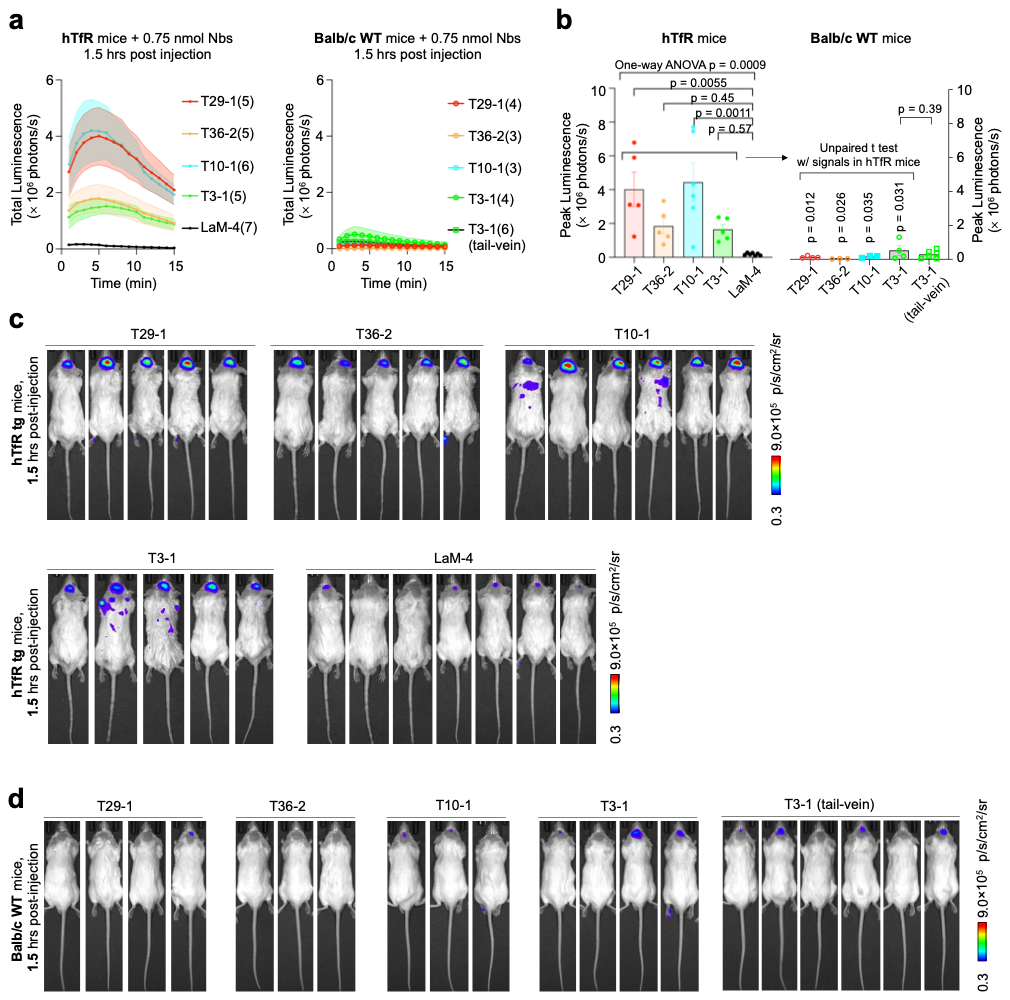

**Supplementary Fig. 9 Screening of hTfR-targeting nanobodies.** **a**, Total bioluminescence intensity over time of different HiBiT-tagged nanobodies injected in hTfR mice (left) and in BALB/c WT mice (right) followed by injection of luciferin (one-quarter of the reference dose, see Methods). Data are presented as mean ± s.e.m. (shaded area). **b**, Quantification and comparison of peak signal intensities at 1.5 h after protein injection. Data are presented as mean values *±* s.e.m. *P* values were calculated using one-way ANOVA test followed by Tukey’s posthoc test (left) or unpaired Student’s t-test (right). **c**, **d,** Bioluminescence images from all mice included in the analyses shown in **a** and **b**. Outliers in the T29-1 and T10-1 Balb/c WT groups were identified using the ROUT method (Q = 1%) in GraphPad Prism and are not shown.

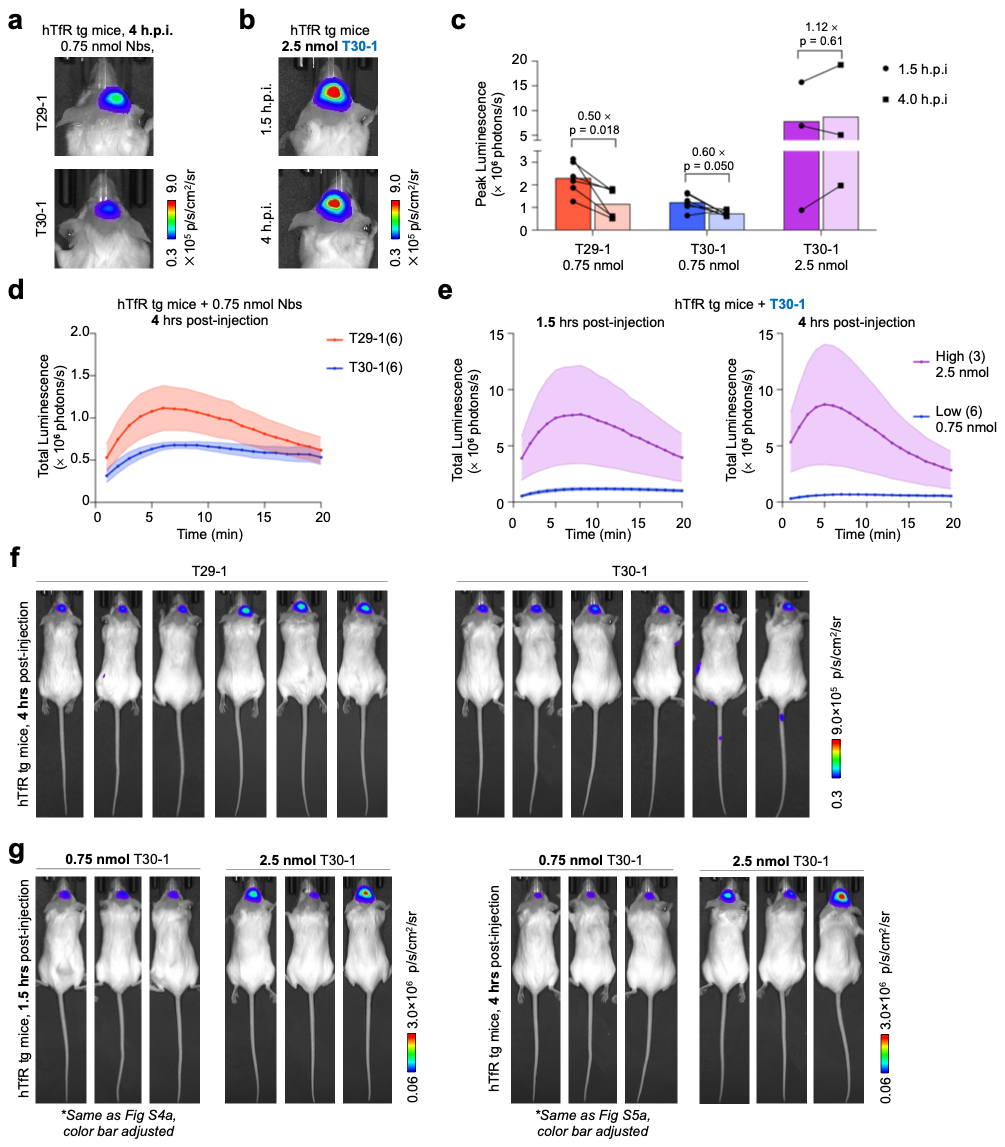

**Supplementary Fig. 10 In vivo bioluminescence profiles of HiBiT-tagged T29-1 and T30-1. a**, Representative images of hTfR tg mice injected with T29-1-HiBiT or T30-1-HiBiT, acquired 4 h after injection. **b**, Representative images of hTfR tg mice acquired at 1.5 h and 4 h after high-dose injection of T30-1-HiBiT (1.6 mg/kg). **c**, Comparison of peak signal intensities at 1.5 h and 4 h after injection of HiBiT-fused nanobodies. Each line represents an individual mouse. P values, paired two-tailed Student's t-test. **d,e**, Total bioluminescence over the imaging window for HiBiT-tagged T29-1 (red) and T30-1 (blue) at 4 h after injection (**d**), and for HiBiT-tagged T30-1 at the indicated doses (**e**), measured at 1.5 h (left) and 4 h (right) after injection (CFz-9, two-thirds of the reference dose; see Methods). Data are presented as mean ± s.e.m. (shaded area). **f,g**, Bioluminescence images of all mice included in the analyses in **a–e**.

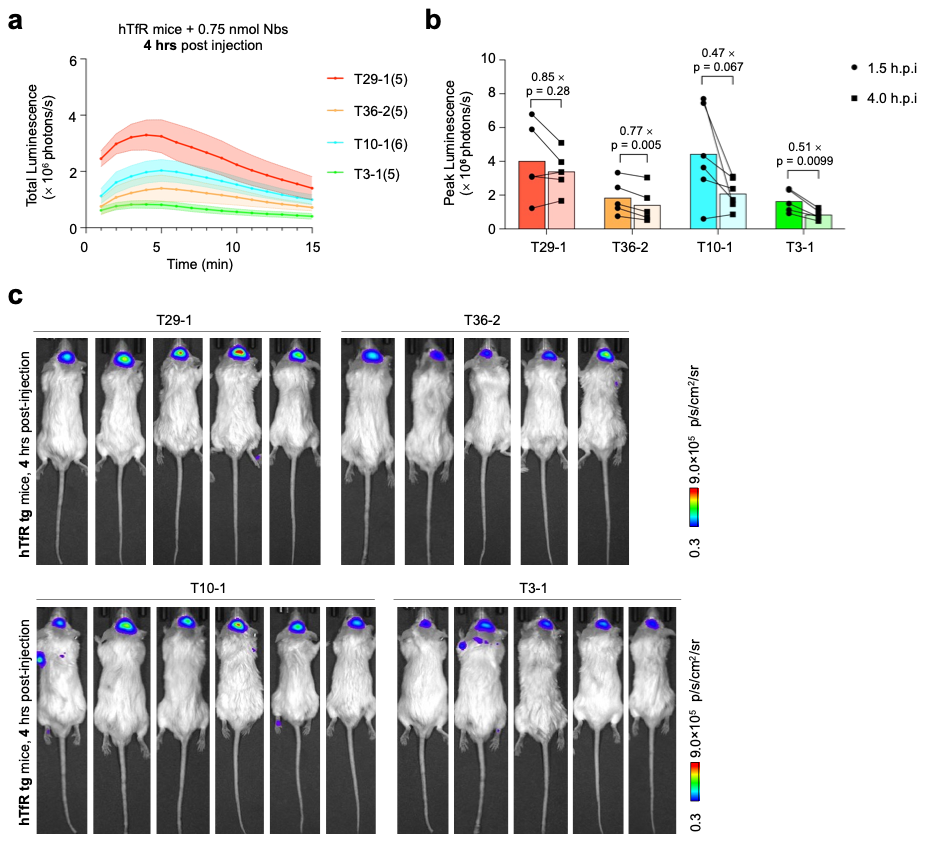

**Supplementary Fig. 11 Time-course analysis of HiBiT-tagged T29-1, T36-2, T10-1, and T3-1.** **a**, Total bioluminescence intensity over time for the indicated HiBiT-tagged nanobodies measured at 4 h post-injection (CFz9, one-quarter of the reference dose; see Methods). Data are presented as mean ± s.e.m. (shaded area). **b**, Comparison of peak signals at 1.5 h and 4 h. Each line represents an individual mouse. *P* values, paired two-tailed Student’s t-test. **c**, Bioluminescence images from all mice included in the analyses shown in **a** and **b**.

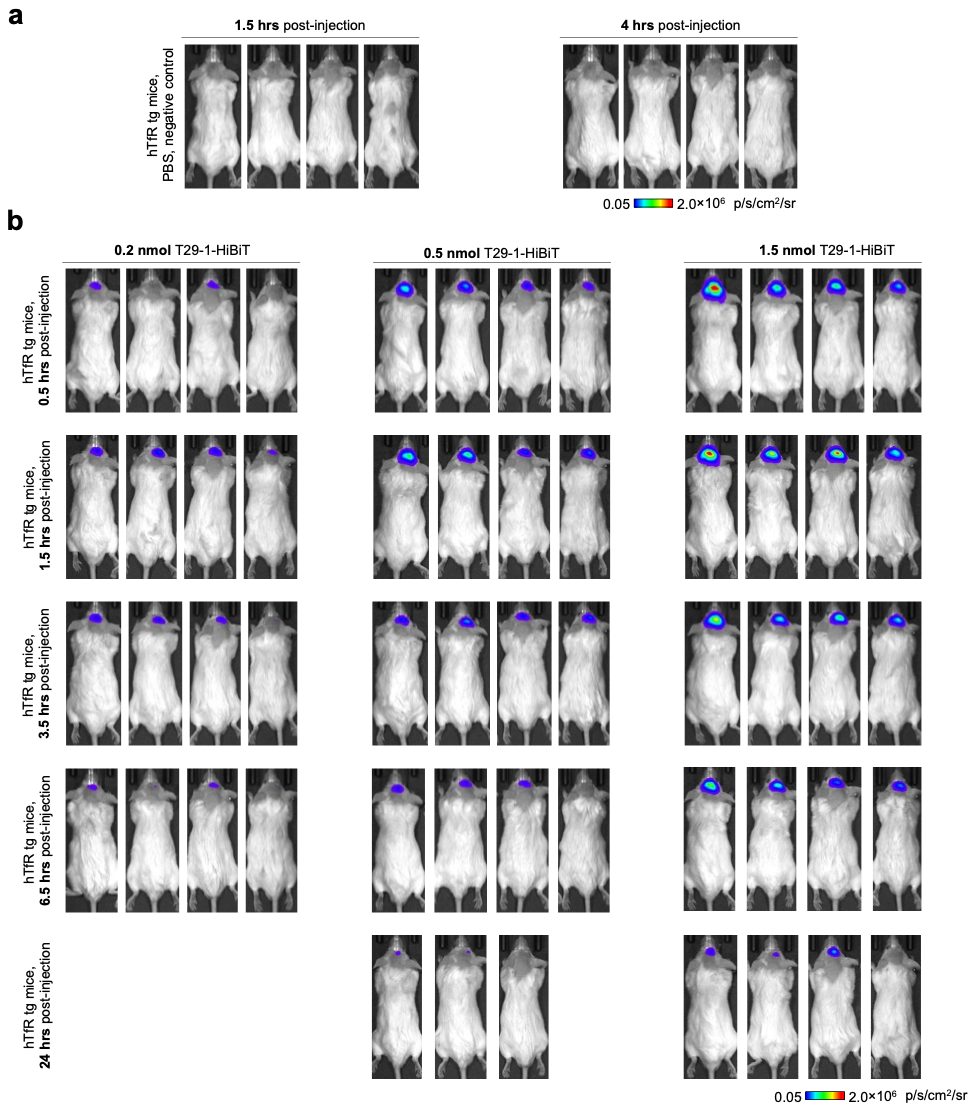

**Supplementary Fig. 12 Bioluminescence images from all the mice used in Fig. 4a-d.**

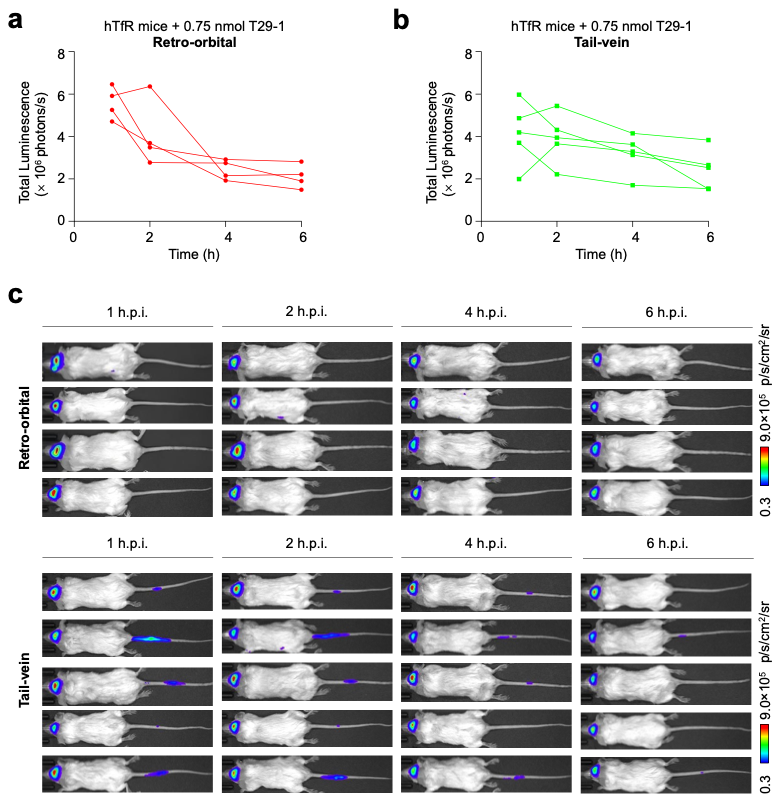

**Supplementary Fig. 13** **Time-course analysis of HiBiT-tagged T29-1 following different administration routes**. **a**, Peak bioluminescence signals measured at 1, 2, 4, and 6 h after retro-orbital injection of T29-1 in hTfR tg mice. **b**, Peak bioluminescence signals measured at 1, 2, 4, and 6 h after tail-vein injection of T29-1 in hTfR tg mice. **c**, Representative images from all mice included in the analyses shown in **a** and **b**. Each line represents an individual mouse. CFz9 administered at one-quarter of the reference dose (see Methods).

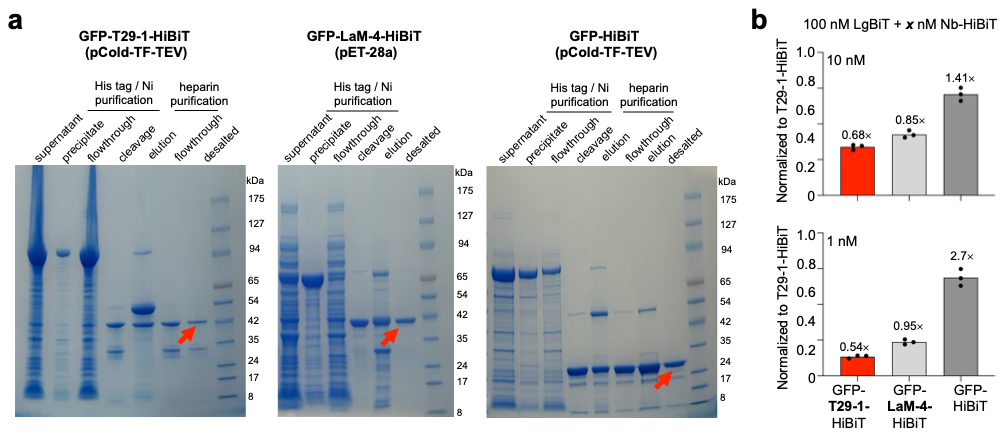

**Supplementary Fig. 14 In vitro characterization of GFP payload fusions. a,** SDS–PAGE analysis of the purified GFP-T29-1-HiBiT, GFP-LaM-4-HiBiT, and GFP-HiBiT fusion proteins. **b**, In vitro bioluminescence generated by complementation between the HiBiT-tagged payload fusions (top, 10 nM; bottom, 1 nM) and 100 nM LgBiT protein.

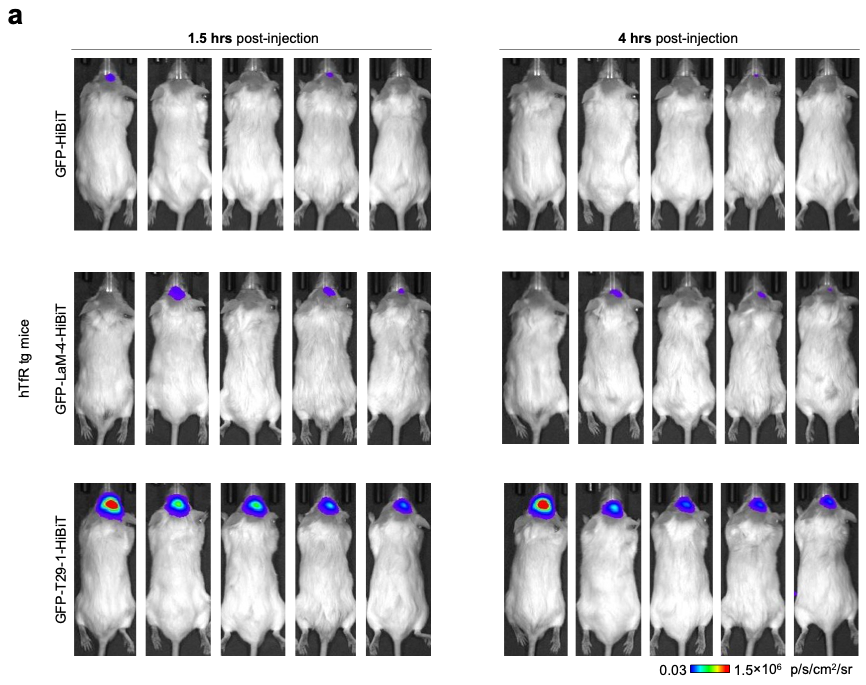

**Supplementary Fig. 15 Bioluminescence images from all the mice used in Fig. 5c,d.**

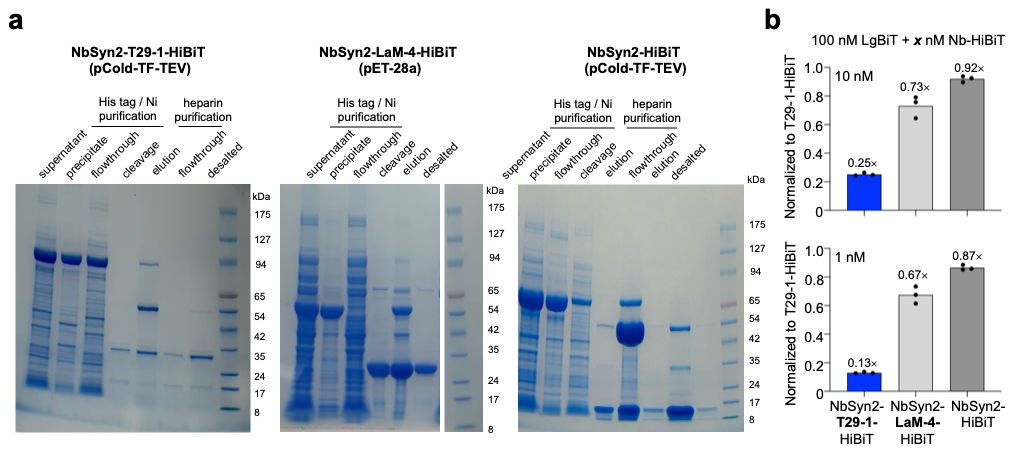

**Supplementary Fig. 16 In vitro characterization of NbSyn2 payload fusions. a,** SDS–PAGE analysis of the purified NbSyn2-T29-1-HiBiT, NbSyn2-LaM-4-HiBiT, and NbSyn2-HiBiT fusion proteins. **b**, In vitro bioluminescence generated by complementation between the HiBiT-tagged payload fusions (top, 10 nM; bottom, 1 nM) and 100 nM LgBiT protein.

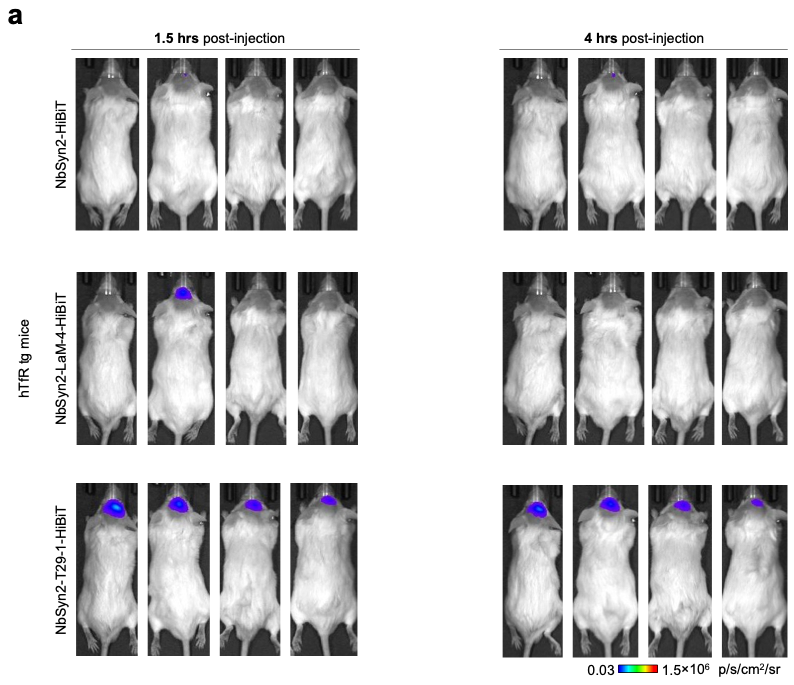

**Supplementary Fig. 17 Bioluminescence images from all the mice used in Fig. 5g,h.**

Supplementary Note 1. **Cytoplasmic expression and purification of HiBiT-fused Nanobodies.**

While Nbs are typically expressed in the oxidizing environment of the bacterial periplasm to facilitate disulfide bond formation, we pursued cytoplasmic expression in *E.coli* to circumvent common drawbacks of periplasmic expression, such as lower yields and more complex protocols^1^. Our initial strategy employed a pET-28a vector incorporating an N-terminal DsbC domain, a disulfide isomerase known to promote cytoplasmic disulfide bond formation^2^ (**Fig. S2A**). Constructs were expressed in Rosetta™ cells and purified via on-column protease-mediated cleavage (**Fig. S2B**). However, only two of the six HiBiT-fused Nbs (T30-1 and LaM-4) was successfully purified using this method. The remaining candidates exhibited low solubility and were sequestered primarily in inclusion bodies, a common challenge associated with cytoplasmic nanobody expression^3^ (**Fig. S2C**).

To overcome this limitation, we employed an alternative vector, pCold-TF^4^, which utilizes a cold-shock promoter and an N-terminal Trigger Factor (TF) chaperone to enhance protein folding and solubility. T29-1 was selected as a representative candidate to optimize the protocol for the challenging Nbs. Because residual N-terminal sequences can compromise Nb binding affinity, T29-1 was first cloned into pCold-TF vectors engineered with either a SUMO or TEV protease cleavage site to ensure minimal amino acid scars post-cleavage (**Fig. S2A**). Unfortunately, neither approach proved effective. The variants were largely insoluble, partitioning primarily into the lysate pellet (**Fig. S2D, E**). Furthermore, the sparse soluble fraction exhibited poor on-column cleavage efficiency, likely due to steric hindrance of the cleavage site by the bulky TF tag (**Fig. S2D, E**).

We therefore evaluated the original pCold-TF vector^4^, which encodes multiple protease cleavage sites (HRV 3C, Thrombin, and Factor Xa) between the N-terminal His₆-TF tag and the HiBiT-fused Nbs sequence (**Fig. S2A**). Although cleavage at these sites leaves a short peptide remnant (10 or 18 amino acids for Thrombin or HRV 3C cleavage, respectively), a potential risk to binding affinity, it offered a solution to the persistent yield issue. Using this vector, T29-1 could be expressed and purified with desirable yield and purity (**Fig. S2F**). Comparing protease options, Thrombin-mediated cleavage consistently resulted in higher protein yields than procedures using HRV 3C protease (**Fig. S2F**). Based on these results, the pCold-TF vector combined with Thrombin-mediated cleavage was adopted as the optimized strategy for cytoplasmic expression and purification of the Nbs that are hard to express and purify (**Fig. S2G**).

Supplementary Note 2. **Comparison of linkers between HiBiT tag and Nbs.**

Linker composition between functional domains is a critical parameter typically requires extensive optimization. We hypothesized that the minimal size of the HiBiT tag would simplify this requirement. To confirm this and justify our selection of the 9-amino-acid flexible linker used in the above Nbs, we compared T29-1 variants with different C-terminal linkers (**Supplementary** **Fig. 3**). Notably, constructs bearing flexible glycine-serine linkers (GS linker) of 3-, 9-, or 18-aa^5^ were all successfully expressed, whereas a 14-aa rigid linker variant failed to yield soluble protein (**Supplementary** **Fig. 3a**). All three GS linker variants demonstrated comparable LgBiT reconstitution activity (**Supplementary** **Fig. 3b, c**) and equivalent binding to both purified and cell-surface hTfR ECD (**Supplementary** **Fig. 3d, e**). Collectively, these data demonstrate that a simple, flexible GS linker is sufficient to preserve the dual functionality of HiBiT-tagged Nbs.
